# Bunyavirus–host interactions reveal convergent immune evasion and broad-spectrum antiviral targets

**DOI:** 10.64898/2026.12.18.775369

**Authors:** Francisco J. Zapatero-Belinchón, Jyoti Batra, Haley L. Stuckmeyer, Stefan Klimaj, Aldo Barrera-Vásquez, Haripriya Parthasarathy, Neelesh Soni, Ursula Schulze-Gahmen, Jamie A. Kelly, Yuan Zhou, Yennifer Delgado, Kenneth Huang, Declan M. Winters, Valentina Pedrero-Classen, Cecilia Vagi-Szmola, Limeng Sun, Zichong Li, Yujin Wu, Alvin Wang, Anne K. Zaiss, Eugenia Fuentes-Luppichini, Sanjog Dhillon, Shabnam Fazlalizadeh, Jennifer M. Hayashi, Danielle L. Swaney, Daisy W. Leung, Brian K. Shoichet, Robert A. Davey, Jenniffer Angulo, Vaithilingaraja Arumugaswami, Andrej Sali, Ignacia Echeverria, Mehdi Bouhaddou, Gaya K. Amarasinghe, Nevan J. Krogan, Melanie Ott

## Abstract

Bunyaviruses cause severe human and livestock diseases yet lack broadly effective therapies. Whether these diverse viruses converge on shared host pathways targeted by existing drugs remains unclear. Using affinity purification mass spectrometry, we mapped 649 high-confidence virus–host protein interactions across five bunyaviruses from four families (Oropouche, La Crosse, Crimean–Congo hemorrhagic fever, Sin Nombre, and Rift Valley fever viruses). Integrating interactomics with structural predictions revealed AP-1 adaptor remodelling and iron–sulfur machinery mimicry by Sin Nombre virus NSs and N proteins, respectively, and binding of pro-apoptotic Bax by Rift Valley fever virus NSm. Antigen presentation emerged as a striking convergence pathway: unrelated bunyaviral proteins targeted the MHC class I pathway through different interactors, reducing viral antigen presentation. Interactome-guided screening identified Na⁺/K⁺-ATPase inhibitors as pan-antivirals active against all bunyaviruses tested, including Crimean–Congo hemorrhagic fever and Andes hantavirus. These findings reveal pathway-level convergence across bunyaviruses and identify shared host vulnerabilities for broad-spectrum antiviral development.

## Introduction

Viruses within the class *Bunyaviricetes* comprise a diverse group of emerging and re-emerging pathogens of major human and animal health concern, with several members causing severe and often lethal disease worldwide and imposing a substantial public health burden^1^. Recent events underscore this ongoing threat: Oropouche virus (OROV; *Orthobunyavirus oropoucheense*) has expanded beyond its historical Amazonian range into previously unaffected regions in Latin America and the Caribbean^2–4^, while a 2026 Andes virus (ANDV; *Orthohantavirus andessense*) outbreak linked to the M/V Hondius expedition cruise ship resulted in 13 cases and three deaths and required a coordinated multinational public-health response^5^. Human-pathogenic bunyaviruses occupy diverse ecological niches and infect humans through multiple transmission routes, including arthropod vectors such as ticks, mosquitoes, sandflies, and midges; contaminated rodent excreta; and contact with body fluids or tissues of infected animals. Mirroring their diverse host and vector range, bunyaviruses can infect multiple tissues including the liver, brain, and lungs, and cause clinical syndromes ranging from systemic hemorrhagic disease and severe pulmonary or cardiopulmonary disease to viral encephalitis^6^. No licensed broadly effective therapeutics are available for bunyavirus infections.

Despite their epidemiological and clinical diversity, bunyaviruses share a remarkably conserved molecular architecture at the genome level. Their tri-segmented negative-sense RNA genomes are replicated and transcribed in the cytoplasm and encode a largely conserved set of protein functions: a multifunctional RNA-dependent RNA polymerase (RdRp), essential for viral RNA synthesis; the nucleoprotein (N), essential for viral RNA encapsidation and ribonucleoprotein assembly; and glycoproteins (Gn and Gc) responsible for membrane entry and virion assembly^7–9^. This shared framework suggests that, despite divergence in hosts, tissue tropism, and pathogenesis, bunyaviruses remain constrained by a common set of cellular systems for their replication^10–12^. Previous mechanistic studies have identified several pathways hijacked by bunyaviruses. For instance, the NSs proteins of Rift Valley Fever virus (RVFV; *Phlebovirus riftense*) and La Crosse virus (LACV; *Orthobunyavirus lacrossense*) target different components of the host transcriptional machinery to shut-off host transcription, thereby limiting expression of interferons and antiviral genes^13–16^. Studies of glycoprotein trafficking, virion assembly, and egress in OROV and Hantaan virus (HTNV; *Orthohantavirus hantanense*) suggest recurring pathways across distinct virus-host interactions^17,18^. Proteomic studies have identified important interactions for individual bunyavirus species or selected viral proteins, but differences in experimental design limit direct comparison across studies^19–24^. However, these findings remain scattered across individual viruses, proteins, and experimental systems. Consequently, the extent to which such convergence occurs across *Bunyaviricetes* and exposes shared antiviral vulnerabilities remains unknown.

Comparative proteomic studies have shown that viral proteins with similar functions from different viral subgenera^25^, genera^26^, or families^27^ can converge on the same host complexes and cellular processes even when they do not interact with the same host proteins. Here, we performed comparative proteomics by systematically mapping the host-virus protein interactome of five bunyaviruses in parallel. We chose OROV, LACV, RVFV, Crimean–Congo hemorrhagic fever virus (CCHFV; *Orthonairovirus haemorrhagiae*), and Sin Nombre virus (SNV; *Orthohantavirus sinnombreense*) because they span four families within the class *Bunyaviricetes* and are of particular public health concern. Comparative analysis revealed extensive divergence among individual host interactors, yet recurrent convergence on overlapping cellular processes. For example, SNV engages the AP-1 adaptor trafficking and cytosolic iron-sulfur (CIA) transfer complexes, whereas the RVFV non-structural M protein (NSm) binds the apoptotic effector Bax. Pathway analysis further identified MHC-I antigen presentation as a recurrently targeted host process, with distinct viral proteins converging on different steps within the pathway. Finally, interactome-guided pharmacological screening identified broad antiviral activity across multiple bunyaviruses.

Together, these findings demonstrate that evolutionarily diverse bunyaviruses converge on shared host pathways and establish a roadmap for identifying broad-spectrum antiviral targets across this diverse class of RNA viruses.

## Results

### AP-MS identifies 649 high-confidence interactors among OROV, LACV, CCHFV, SNV, and RVFV

*Bunyaviricetes* genomes are typically organized into three segments—small (S), medium (M), and large (L)—encoding structural and non-structural proteins that coordinate replication, assembly, and immune evasion **(Fig. 1A, Table S1)**. To systematically define host factors co-opted by bunyaviruses, we mapped protein–protein interactions across five representative viruses spanning four families: OROV, LACV, CCHFV, SNV, and RVFV (**Fig. 1B**).

**Figure 1.**
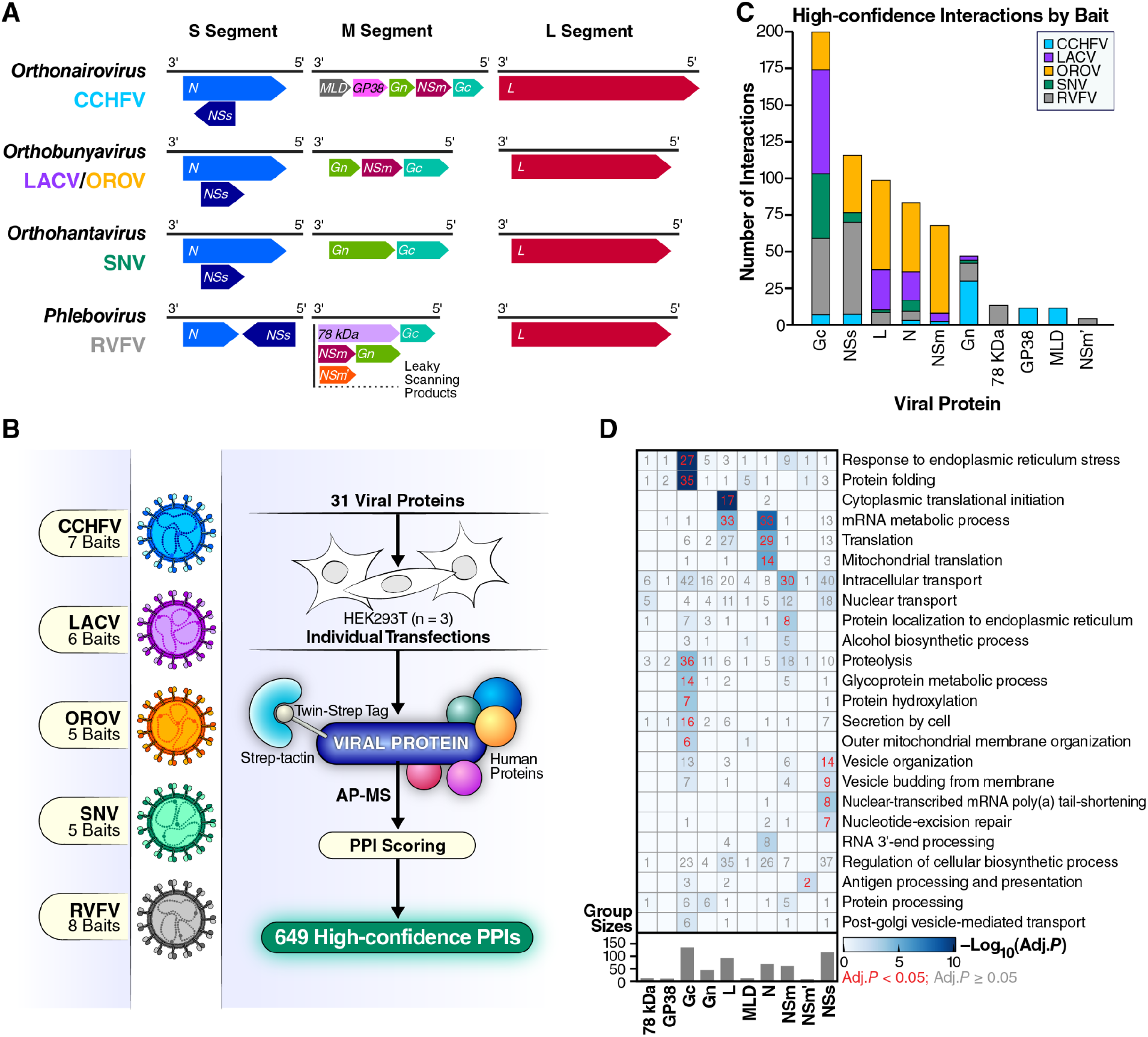
Comparative affinity purification mass spectrometry (AP-MS) of virus-host protein-protein interactions (PPIs) across five bunyaviruses. **(A)** Schematic of the tri-segmented genome organization of *Orthobunyavirus* Oropouche virus (OROV) and La Crosse virus (LACV); *Orthonairovirus* Crimean-Congo hemorrhagic fever virus (CCHFV), *Orthohantavirus* Sin Nombre virus (SNV), and *Phlebovirus* Rift Valley fever virus (RVFV). Viral proteins encoded by the Small (S), Medium (M), and Large (L) genome segments are color-coded. **(B)** Experimental workflow for AP–MS and identification of high-confidence PPIs (HC-PPIs). **(C)** Number of HC-PPIs for each viral protein group. Bars are color-coded by virus and stacked by viral protein to indicate bait contribution to the total number of interactions. **(D)** Gene Ontology (GO) biological process enrichment analysis of human proteins interacting with each viral protein group. Heatmap shows top enriched non-redundant GO terms. Cell values indicate the number of HC-PPIs associated with each GO term, and font color indicates significance (red, adjusted P < 0.05; grey, adjusted P ≥ 0.05) by one-sided Fisher’s exact test. Cell shading represents enrichment significance [−log10(adjusted P value), hypergeometric test]. Bars below indicate total interactions for each viral protein group.

To perform AP-MS, we generated codon-optimized constructs bearing a Twin-Strep^®^ tag at either the N-terminus (for N proteins) or C-terminus, expressed them individually in human HEK293T cells, widely used for interaction proteomics due to high transfection efficiency^26,28^. Protein expression and expected subcellular localization were confirmed for all constructs **(Fig. S1A,B; S2-S6)**, except CCHFV L and OROV Gn, which were excluded due to cloning constraints. Viral protein recovery was consistent across all 31 baits, ensuring robust AP–MS performance **(Fig. S1C)**. Overall, we identified 649 high-confidence virus-human protein–protein interactions (HC-PPIs) **(Fig. 1B)**. OROV displayed the largest interactome (235 preys), followed by RVFV (153), LACV (126), CCHFV (68), and SNV (61) **(Fig. S7A,B)**. The viral glycoprotein Gc captured the most HC-PPIs (200), followed by NSs (117), L (99), N (84), NSm (67), and Gn (47) (**Fig. 1C**). No HC-PPIs were detected for LACV NSs, consistent with our observed anomalous perinuclear localization^14^ **(Fig. S3)**, or for RVFV NSm, reflecting low recovery and variability across replicates **(Fig. S1C)**.

Gene ontology (GO) enrichment analysis **(Fig. 1D; Fig. S7B,C)** showed that interactomes of the L and N, which together mediate viral transcription and replication in the cytosol^9^, were enriched for RNA biological processes and translation-associated machinery, suggesting a link between viral RNA synthesis and host translation. Similarly, M-segment proteins Gc and Gn, which traffic through the endoplasmic reticulum (ER) and Golgi^29^, were associated with ER stress responses and protein folding, but also with the outer mitochondrial membrane. In addition to its known role in viral morphogenesis and trafficking, NSm interactors were unexpectedly enriched for nucleocytoplasmic transport factors, suggesting potential perturbation of nuclear import and export **(Fig. S7B)**. NSs interactors were enriched for factors involved in cytoplasmic budding and vesicle organization, as well as histone binding, implicating NSs in membrane remodeling and trafficking and suggesting a potential role in epigenetic regulation consistent with its predominantly nuclear localization **(Fig. S3-S6)**.

### Comparative PPI networks reveal distinct host-interaction landscapes across bunyaviruses

To uncover overlaps between the five viral interactomes, we visualized the PPIs as networks in which each viral protein is at the center of a hub and interactions radiate outward to host-protein nodes. Building a single network for all five viruses proved visually challenging and thus, we built two separate networks: one for the closely related *Orthobunyaviruses*, OROV and LACV **(Fig. 2A, Fig. S7D)**, and one for the RVFV, CCHFV, and SNV, spanning three Bunyaviricetes’ families **(Fig. 2B, Fig. S7E)**. These networks leverage interaction scores (K, the average of MiST and SAINT scores), allowing us to determine whether HC-PPIs identified in one virus are also detected, albeit at lower confidence, in the others. Overall, we identified 24 protein complexes and 17 biological processes across the two networks, revealing recurrent engagement of host machinery involved in RNA metabolism, protein folding, ER proteostasis, cellular trafficking, and innate immune regulation **(Figure 2)**. We next examined these interaction profiles by viral protein, highlighting both shared and virus-specific HC-PPIs that recapitulate known bunyavirus biology or suggest previously unrecognized functions.

**Figure 2.**
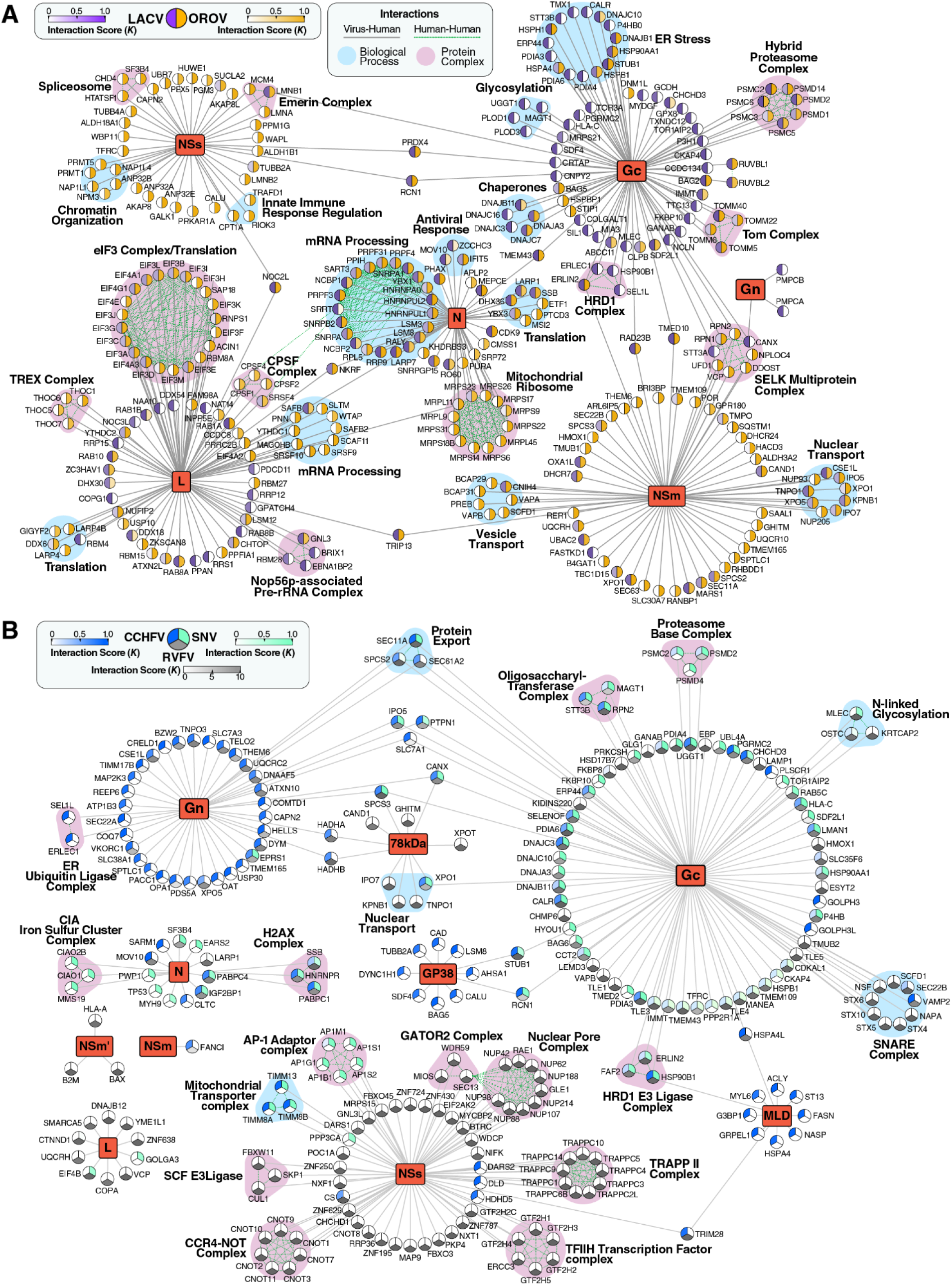
Proteome-wide virus-host interaction networks across five viruses from four bunyavirus families. **(A)** Protein-protein interaction (PPI) network for the Orthobunyaviruses LACV (purple) and OROV (yellow). **(B)** PPI network for CCHFV (blue), SNV (green), and RVFV (grey). Viral proteins are represented as red rectangles and interacting human proteins are shown as circular nodes. Human protein nodes are divided into virus-specific sections and color-coded by virus. Color intensity reflects the interaction score (K), calculated as the average of SAINT and MiST scores, which allows us to visualize both HC-PPIs and PPIs detected by AP-MS but falling below high-confidence thresholds. White nodes indicate proteins not detected for the corresponding virus. Virus–human and human–human PPIs are shown as solid grey lines and dotted green lines, respectively. CORUM-curated protein complexes (pink halos) and GO term-enriched biological processes (light blue halos) are depicted. Networks represent three biologically independent replicates.

*Orthobunyavirus* N and L are essential components of the viral replication machinery, with L catalyzing viral RNA synthesis and N encapsidating viral RNA^9^. Viral transcription is coupled to translation of nascent viral mRNAs, preventing premature transcription termination^30^. Consistent with this coupling, LACV and OROV N and L shared 64% and 35% of interactors associated with RNA processing, export, and translation **(Fig. 2A)**. For instance, LACV and OROV N captured the nuclear cap-binding complex (NCBP1/NCBP2), regulator of mRNA maturation, export, and translation also co-opted by Influenza A virus (IAV) nucleoprotein^31^. As previously observed for other viral proteins^26,28,32,33^, LACV and OROV L associated with the eukaryotic initiation factor 3 (eIF3) complex and N with the mitochondrial ribosome, further connecting both viral proteins to host translational machinery. Although we found only 17 N and 10 L host factors in the CCHFV, SNV and RVFV interactome, 59% and 10%, respectively, were shared by at least one other virus and were also involved in transcription and translation **(Fig. 2B)**. SNV N uniquely associated with all three components of the cytosolic iron-sulfur cluster transfer complex (CIAO1, CIAO2B, and MMS19), an interaction not previously reported for negative-sense RNA viruses, suggesting a potential role for iron-sulfur cluster biology in SNV infection **(Fig. 2B)**.

Interestingly, bunyavirus N also interacted with various antiviral restriction factors. OROV and LACV N specifically interacted with ZCCHC3 and IFIT5 **(Fig. 2A)**, whereas CCHFV and RVFV N interacted with MOV10 **(Fig. 2B)**. MOV10 blocks RNP assembly of severe fever with thrombocytopenia syndrome virus (SFTSV) and related bunyaviruses^34^. ZCCHC3 binds viral RNA to promote RIG-I-mediated innate immune responses^35^, whereas IFIT5 recognizes uncapped or 5′ppp viral RNA, inhibiting replication of certain negative-sense RNA viruses^36^. Together, these interactions highlight N as a focal point of innate immune pressure.

Glycoproteins Gc and Gn form heterodimers that are key for cellular entry and egress together with NSm^8,29^. We decided to express them separately to investigate their individual roles. Although Gn interactor recovery was low and uneven across viruses **(Fig. 2A,B)**, the Gc interactome was larger and more conserved, with 37% overlap between LACV and OROV **(Fig. 2A)** and 34 interactors shared among CCHFV, RVFV, and SNV **(Fig. 2B)**, suggesting conserved host requirements for Gc folding and processing. Indeed, Gc broadly associated with N-glycosylation and calnexin/calreticulin (CANX, CALR) folding machinery, consistent with glycoprotein maturation in Dengue virus (DENV) and IAV^37,38^. Strikingly, these interactions were largely absent from OROV Gc, suggesting distinct folding and quality-control requirements or engagement of alternative viral or host factors during Gc maturation **(Fig. 2A)**. Gc also associated with HSP70/HSP90 co-chaperones, the proteasome, and the HRD1 E3 ligase complex, linking Gc processing to ER-associated protein folding, stress, and degradation^39,40^. Surprisingly, LACV and OROV Gc associated with the mitochondrial Translocase of the Outer Membrane (TOM) complex, the major entry gate for mitochondrial proteins and a known target of IAV PB1-F2 during innate immune antagonism^41^, revealing an unexpected connection between orthobunyavirus Gc and mitochondrial protein-import machinery **(Fig. 2A)**. Interestingly, CCHFV and SNV glycoproteins interacted with the nucleocytoplasmic transport machinery, whereas this machinery was engaged by OROV and LACV NSm **(Fig. 2B)**. This suggests that regulation of nucleocytoplasmic transport is key across bunyaviruses, but the viral protein controlling this process varies between families.

The M-segment proteins specific to CCHFV and RVFV displayed distinct interaction profiles **(Fig. 2B)**. CCHFV GP38 and MLD have been implicated in viral assembly^42^, but their functions remain incompletely understood. Whereas GP38 primarily associated with secretory pathway and proteostasis machineries, consistent with a role in glycoprotein maturation, MLD associated with proteins involved in *de novo* lipogenesis (FASN, ACLY), stress-granule formation (G3BP1), and transcriptional repression (TRIM28). These host functions are implicated in viral replication and antiviral immune regulation^27,43,44^, pointing to potential MLD functions beyond viral assembly. RVFV 78 KDa, an NSm/pre-Gn fusion protein implicated in virus dissemination in mosquitos^45^, interacted with both subunits of the mitochondrial trifunctional protein complex (HADHA/HADHB), suggesting a role in mitochondrial fatty-acid β-oxidation. 78 KDa also associated with multiple nuclear-transport factors, including Exportin 1 (XPO1), suggesting also a role in nucleocytoplasmic transport. RVFV NSm’, an N-terminally truncated version of NSm translated from an alternative start codon^45^, interacted with only three proteins, the apoptosis regulator BCL2-associated X protein (BAX), and the two MHC-I components human leukocyte antigens A (HLA-A) and β2-microglobulin (B2M), strongly suggesting roles in apoptosis and immune evasion. As no HC-PPIs were recovered for the full-length NSm, we cannot rule out that it shares these interactions with NSm’. Together, these data suggest that virus-specific M-segment products broaden the functional reach of the bunyaviral glycoprotein locus, engaging distinct host functions in metabolism, immune regulation, proteostasis, and cell survival, while converging on common processes such as nucleocytoplasmic transport.

NSs is a major bunyavirus virulence factor that suppresses host transcription and antiviral gene expression and is highly divergent across species^46^. This divergence was evident in our dataset, as NSs interactomes showed little to no overlap even between the two largest NSs interactomes, RVFV (64) and OROV (40). OROV NSs associated with chromatin organization, splicing, and innate immune regulators, suggesting potential roles in transcriptional and post-transcriptional host shut-off and immune antagonism **(Fig. 2A)**. RVFV NSs recovered previously documented interactors involved in innate immunity and translation shut-off **(Fig. 2B)**, including the SCF E3 ligase complex and its targets Protein kinase R (PKR/EIF2AK2) and p62 (GTF2H1)^15,16,47,48^. RVFV NSs not only bound the previously reported TFIIH transcription factor subunit p62, but all six members of the complex. RVFV NSs also captured 10 nuclear pore proteins, including Ribonucleic acid export 1 (RAE1) and Nucleoporin NUP98, previously implicated in RVFV NSs nuclear import and host mRNA export^15,49^. Importantly, we also identified three previously unreported complexes **(Fig. 2B)**: the GATOR2 complex, a positive regulator of mTORC1 signaling^50^, the cytosolic CCR4-NOT deadenylase^51^, and the complete TRAPP II complex, involved in intra-Golgi and endosome-Golgi trafficking^52^. These interactions expand the potential functions of RVFV NSs beyond host shut-off, suggesting roles in nutrient signaling, mRNA turnover, and intracellular trafficking. CCHFV NSs associated with mitochondrial proteins involved in transport, energy metabolism (Citrate synthase, CS; Dihydrolipoamide dehydrogenase, DLD), and translation (Aspartate–tRNA ligase, DARS2), supporting its reported mitochondrial localization^53^ and suggesting unrecognized roles in mitochondrial metabolism and protein homeostasis. (**Fig. 2B**). Although SNV NSs also associated with the mitochondrial import complex, it uniquely captured all five members of the adaptor-1 (AP-1) complex, pointing to a novel role in trans-Golgi/endosomal trafficking. Together, these data suggest that NSs proteins have evolved to engage distinct host functions across bunyaviruses while retaining their common role as virulence factors.

Collectively, these interaction maps define the host-interaction landscapes of individual bunyaviral proteins and reveal substantial diversity in the cellular machinery engaged across viruses and protein classes. While several host complexes recur across the dataset, most interactions are specific to individual viral proteins or species, highlighting distinct molecular strategies for remodeling RNA metabolism, proteostasis, intracellular trafficking, organelle function, and innate immune regulation.

### Structural modelling infers mechanisms of viral host manipulation

To help us prioritize candidate direct host interactors, we leveraged deep-learning-based structure prediction, which enables systematic interrogation of protein–protein interactions at structural resolution^54,55^. We screened all HC-PPIs with pairwise AlphaFold3 (AF3) predictions^54^ across 25 models generated from five seeds for each protein pair, assessing prediction confidence and consistency by mean and maximum interface predicted TM-scores (ipTM) **(Fig. 3A, S8A)** and considering predictions with both mean- and max-ipTM ≥ 0.4 as confident.

**Figure 3.**
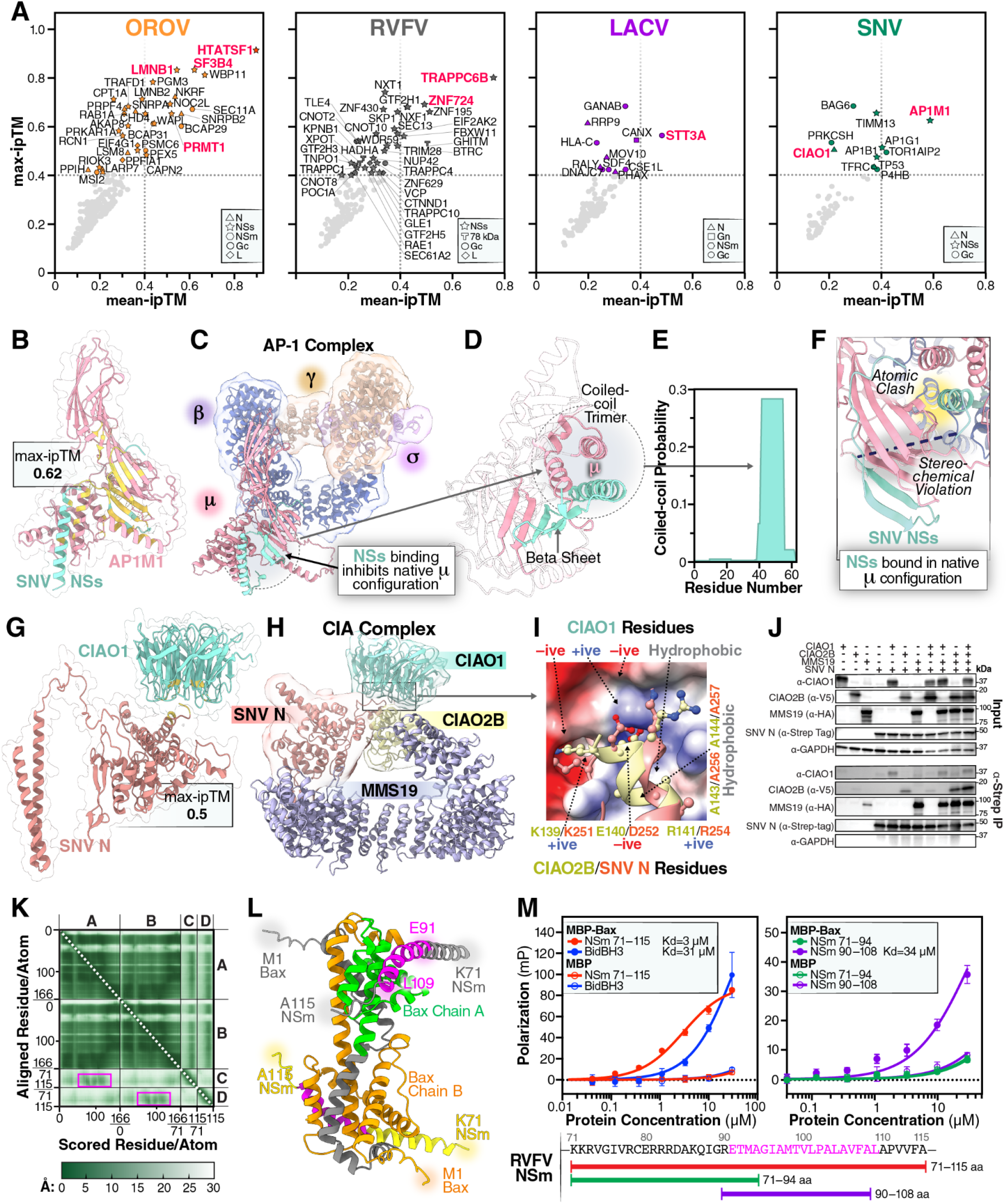
Structural modeling provides mechanistic insight into bunyavirus–host interactions identified by AP-MS. **(A)** AlphaFold 3 (AF3)-based structural screen of HC-PPIs for LACV, OROV, RVFV, and SNV. Plots show mean interface predicted template modeling (mean-ipTM) versus maximum ipTM scores (max-ipTM) across 25 models generated from five seeds for each protein pair. Dashed lines indicate 0.4 mean-ipTM and max-ipTM thresholds. Host proteins above either threshold are labeled and shaped according to the interacting viral protein. Proteins labeled in red are highlighted in this work. **(B)** AF3-predicted structure of the SNV NSs–AP1M1 and its max-ipTM score. **(C)** Integrative model of SNV NSs bound to the µ subunit (AP1M1) in the AP-1 adaptor complex. **(D)** Close-up of the predicted SNV NSs-AP-1 µ interface, highlighting beta-sheet formation and the predicted coiled-coil region of SNV NSs. **(E)** Predicted coiled-coil probability across SNV NSs. **(F)** Structural representation of SNV NSs bound to µ in its native AP-1 complex, highlighting unfavorable physical interactions. Dashed line indicates hypothetical separation between SNV NSs residues **(G)** AF3 prediction of SNV N–CIAO1 interaction. **(H)** Integrative model of SNV N bound to the cytoplasmic iron-sulfur assembly (CIA) targeting complex, comprising CIAO1, CIA2OB, and MMS19. **(I)** Comparison of the SNV N–CIAO1 and CIAO2B–CIAO1 binding interfaces. Positively charged (+ve, blue), negatively charged (−ve, red), and hydrophobic (grey) residues at the interfaces are highlighted. CIAO2B (olive) and SNV N (orange) residues with similar physicochemical properties are juxtaposed. **(J)** Affinity co-purification of SNV N with members of the CIA complex. Proteins were expressed for 48 h in HEK293T cells at the indicated combinations prior to lysis and Streptavidin bead pull-downs. Proteins were detected with the indicated antibodies in lysates (Input) and purified complexes (Strep IP). **(K)** Predicted aligned error (PAE) heatmap for the AF3-predicted RVFV NSm_71-115_ interaction with Bax (aa 1-166) dimer. Color shading indicates expected position error between chains, and fuchsia boxes highlight potential NSm interactions with Bax with lowest PAE. **(L)** AF3 model of RVFV NSm_71-115_ bound to Bax_1-166_ at a 2:2 (mol/mol) ratio. NSm chains in grey or yellow bind Bax chains in grey/green (A) or orange (B), respectively, with the predicted NSm-binding region highlighted in fuchsia and Bax binding domain in green for Bax chain A. **(M)** Fluorescence-polarization analysis of MBP-BAX binding to carboxyfluorescein-labeled RVFV NSm-derived peptides, as depicted below. Left panel, binding of RVFV NSm aa 71–115 and BidBH3 to MBP-Bax or MBP. Right panel, binding of RVFV NSm aa 71–94 and 90–108 peptides to MBP-Bax or MBP. Data represent the mean of three independent assays performed in triplicate and error standard error of the mean (sem).

Of 16 confident predictions for OROV, 10 (62.5%) involved NSs **(Fig. 3A)**. These proteins were mostly nuclear and involved in pre-mRNA splicing, epigenetic regulation, and nuclear organization **(Fig. S8B-E)**, supporting the direct association of OROV NSs with nuclear regulatory machinery identified in the interaction network.

For RVFV, six of seven (85.7%) confident predictions also involved NSs, including the reported interactors TFIIH p62 and the SCF E3 ubiquitin ligase component FBXW11^15,48^. Other known RVFV NSs direct interactors, including PKR/EIF2AK2, NUP42, and RAE1, were below the mean ipTM threshold but enriched at maximum ipTM, suggesting that the latter metric may better predict direct interactions **(Fig. 3A)**. AF3 predicted NSs binding to the outer surface of trafficking protein particle complex subunit 6B (TRAPPC6B) **(Fig. S8G)**, suggesting that this subunit mediates NSs engagement with the TRAPP II complex **(Fig. 2B)** to hijack vesicle trafficking. AF3 also predicted direct interactions between RVFV NSs and six KRAB zinc finger proteins (KZFPs), a previously unrecognized association. KZFPs are transcriptional repressors that recruit KAP1/TRIM28 through their N-terminal KRAB domain to repress transposable elements^56^. Among them, ZNF724 was predicted to “wrap around” RVFV NSs, with NSs making extensive contact with its KRAB domain **(Fig. S8F)**. Similar KRAB-domain binding was predicted for ZNF194 (data not shown), suggesting that NSs may interfere with KZFP-mediated transcriptional repression by targeting their KRAB domain.

None of the CCHFV proteins scored above the threshold **(Fig. S8A)**, while the only reliable LACV prediction linked Gc and STT3 oligosaccharyltransferase complex catalytic subunit A (STT3A) **(Fig. S8H)**. STT3A binds Lassa virus (LASV) GPC and affects viral release^57^, suggesting a similar role in LACV infection.

SNV yielded the most comprehensive set of predictions **(Fig. 3A)**. AF3 predicted direct binding of SNV N to CIAO1 and NSs to AP1M1, consistent with their respective associations with the complete CIA and AP-1 complexes **(Fig. 2B)**. Given the limited characterization of these viral proteins and the fact that these complexes have not previously been linked to hantavirus infection, we selected these interactions for further investigation.

### SNV NSs engages the AP-1 μ subunit in a cargo-incompatible configuration

The AP-1 adaptor complex is a heterotetramer composed of γ1 (AP1G1), β1 (AP1B1), μ1 (AP1M1), and σ1 (AP1S1) subunits that recognizes sorting signals on transmembrane cargo and packages them into clathrin-coated vesicles for trafficking between the trans-Golgi network (TGN), endosomes, and plasma membrane^58^. In the native complex, these subunits form a heterotetramer comprising γ1–σ1 and β1–μ1 subcomplexes, positioning the μ1 C-terminal domain within the assembled structure (**Fig. S9A, B**).

AF3 predicted direct binding of SNV NSs to the AP-1 μ1 subunit (AP1M1) with a max-ipTM of 0.62 **(Fig. 3B)**. NSs-µ1 was indeed the strongest predicted direct interaction among all AP-1 subunits, with a minimum predicted aligned error (PAE) of 1.09 Å at the interface **(Fig. S9C)**. We therefore restrained this interface to build an integrative structure model of the assembled AP-1 complex^59^. Consistent with the AF3 model, SNV NSs binds along µ1, extending its β-sheet and forming a trimeric coiled-coil through an NSs region with coiled-coil propensity **(Fig. 3C-E)**. Strikingly, NSs binding remodels µ1 into a conformation incompatible with native AP-1, with extensive steric clashes **(Fig. 3F)**.

To verify the model, we co-expressed SNV NSs with individual AP-1 subunits and their combinations and purified complexes by Strep Tag affinity purification (**Fig. S9D**). As predicted, µ1 was the strongest interactor and co-purified both alone and with other AP-1 subunits. Unexpectedly, NSs levels declined upon AP-1 subunit co-expression, most prominently with σ1, indicating that AP-1 assembly affects NSs abundance. Together, these data support a model in which NSs remodels μ1 into a conformation incompatible with native AP-1 architecture, likely perturbing AP-1-dependent cargo trafficking.

### SNV N mimics the CIAO2B-binding interface of the CIA machinery

Cytosolic Iron-Sulfur Assembly Component 1 (CIAO1) and 2B (CIAO2B), together with MMS19 Cytosolic Iron-Sulfur Assembly Component (MMS19), form the CIA targeting complex, which transfers iron–sulfur (Fe-S) clusters to nuclear and cytosolic proteins^60^. Fe-S clusters are required for DNA replication and repair, protein translation, and viperin antiviral activity^60,61^. AF3 predicted that the C-terminus of SNV N binds the CIAO2B-interacting basal face of the CIAO1 β-propeller **(Fig. 3G)** with a max-ipTM of 0.5. Integrative modeling positioned N at the CIAO1-CIAO2B-MMS19 client protein binding interface **(Fig. 3H)**^62^. Notably, the model revealed a flexible SNV N loop, spanning amino acids (aa) 242–260, inserted into the CIAO1 basal-face groove that was absent from the pairwise AF3 interface, revealing an interaction mode only apparent in the assembled complex. At this interface, SNV N K251, D252, and R254 mimic the electrostatic properties of CIAO2B K139, E140, and R141, while SNV N A256–A257 mimic the hydrophobic properties of CIAO2B A143–A144 **(Fig. 3i)**.

SNV N short linear motif (SLiM) alignment **(Fig. S9E)** revealed that Andes virus (ANDV), a closely related New World hantavirus, contains a motif at the same position in N that preserves key polar K251 and hydrophobic A256–F257 residues. In contrast, CCHFV N resembles the interface but contains a lysine at position 270 within the critical hydrophobic patch, whereas RVFV and OROV N show only weak similarity, and LACV N lacks the motif, suggesting that this CIA-targeting mechanism may be restricted to hantaviruses.

We confirmed this model by co-expressing SNV N with CIAO1, CIAO2B, and MMS19 individually or in combination **(Fig. 3J)**. SNV N co-purified with all three proteins, with MMS19 as the strongest interactor. Modeling of the dimeric CIA complex positioned SNV N in direct contact with both MMS19 subunits, potentially explaining its strong recovery during co-purification **(Fig. S9F)**. Notably, this interface emerged without an N–MMS19 restraint, suggesting that CIA oligomerization may contribute to N engagement with MMS19. Co-expression of CIAO1 and CIAO2B reduced their recovery with SNV N in the absence of MMS19 but not in its presence, consistent with N and CIAO2B engaging overlapping surfaces on CIAO1. Thus, SNV N mimics the CIAO2B interface to compete for CIAO1 binding, potentially perturbing CIA complex function.

### A RVFV NSm/NSm’ hydrophobic helix binds the pro-apoptotic factor Bax

RVFV NSm is a well-known anti-apoptotic protein that localizes to the mitochondrial outer membrane^63,64^. Its anti-apoptotic activity maps to C-terminal aa 71–115^63^, but the underlying mechanism remains unknown because NSm lacks a canonical Bcl-2 homology domain.

We found that RVFV NSm’ interacts with the master pro-apoptotic protein Bax **(Fig. 2B)**. Bax was also detected in the RVFV NSm interactome below our HC-PPI threshold (data not shown). Pairwise AF3 predictions with full-length Bax did not yield confident NSm’–Bax models **(Fig. 3A).** However, modeling a 2:2 complex of Bax aa 1–166 and RVFV NSm/NSm’ aa 71–115 yielded a confident Bax–NSm interface (pTM 0.64; ipTM 0.60), positioning NSm E91–L109 within the canonical BH3-binding groove of Bax **(Fig. 3K,L, S9G)**. This groove regulates Bax activation and oligomerization by engaging BH3 helices, including Bid (PDB ID 4BD2)^65^, and can accommodate Bax’s own C-terminal helix (PDB ID 5W60)^66^, suggesting a regulatory function of NSm through engagement in this groove. To independently assess this interface, we performed molecular dynamics (MD) simulations of NSm aa 14-115, 71-115, and 92–115 with dimeric Bax aa 12–166, supporting a role of NSm C-terminal in Bax binding **(Fig. S9I-L)**.

We next assessed binding of RVFV NSm 71-115 peptide to Bax *in vitro* using fluorescence polarization **(Fig. 3M, S9H)**. The peptide specifically bound Maltose-Binding Protein (MBP)-Bax **(Fig. 3M, left panel)** and Bax **(Fig. S9H)** with apparent dissociation constants (Kd) of 3 ± 0.22 μM and 2.3 ± 0.82 μM, respectively. Binding was approximately tenfold tighter than that of the canonical Bid BH3 control peptide, which bound MBP-Bax and Bax with Kd values of 31 ± 9.2 µM and 20.8 ± 8.1 μM, respectively. We further mapped Bax binding to the hydrophobic C-terminal region of NSm (aa 90-108), which retained binding at ∼10-fold lower affinity **(Fig. 3M, right panel)**. Thus, the AF3-predicted hydrophobic region directly binds Bax but does not fully account for the higher affinity of aa 71–115.

Together, these findings suggest a molecular mechanism for the anti-apoptotic activity of RVFV NSm first described nearly two decades ago, whereby a hydrophobic helical motif within its C-terminal region directly engages the BH3-binding groove of Bax. Since both NSm and Bax are located in the mitochondrial outer membrane, a lateral, in-membrane handoff is energetically possible.

### Divergent bunyaviral interactomes converge on shared cellular pathways, including antigen presentation

To identify bunyavirus–wide biology, we firstly attempted to assess HC-PPI conservation across all five viruses. While 388 interactors were enriched for a single virus, only 85, 23, and four were shared by two, three, and four viruses, respectively. Notably, no host factor was confidently shared across all five viruses **(Fig. 4A)**. We therefore performed network propagation to determine whether bunyavirus-wide conservation emerged at the level of cellular pathways rather than individual host proteins, as reported for other virus groups^25,26^. Despite limited HC-PPI conservation, this analysis revealed substantial functional overlap **(Fig. 4B)**. Some convergent pathways, including RNA metabolism, gene expression, and protein homeostasis, were already apparent from the individual interactomes **(Fig. 1D, 2)**. Others less so, including mitochondrial and energy metabolism, DNA and chromosome organization, and, most strikingly, antigen presentation.

**Figure 4.**
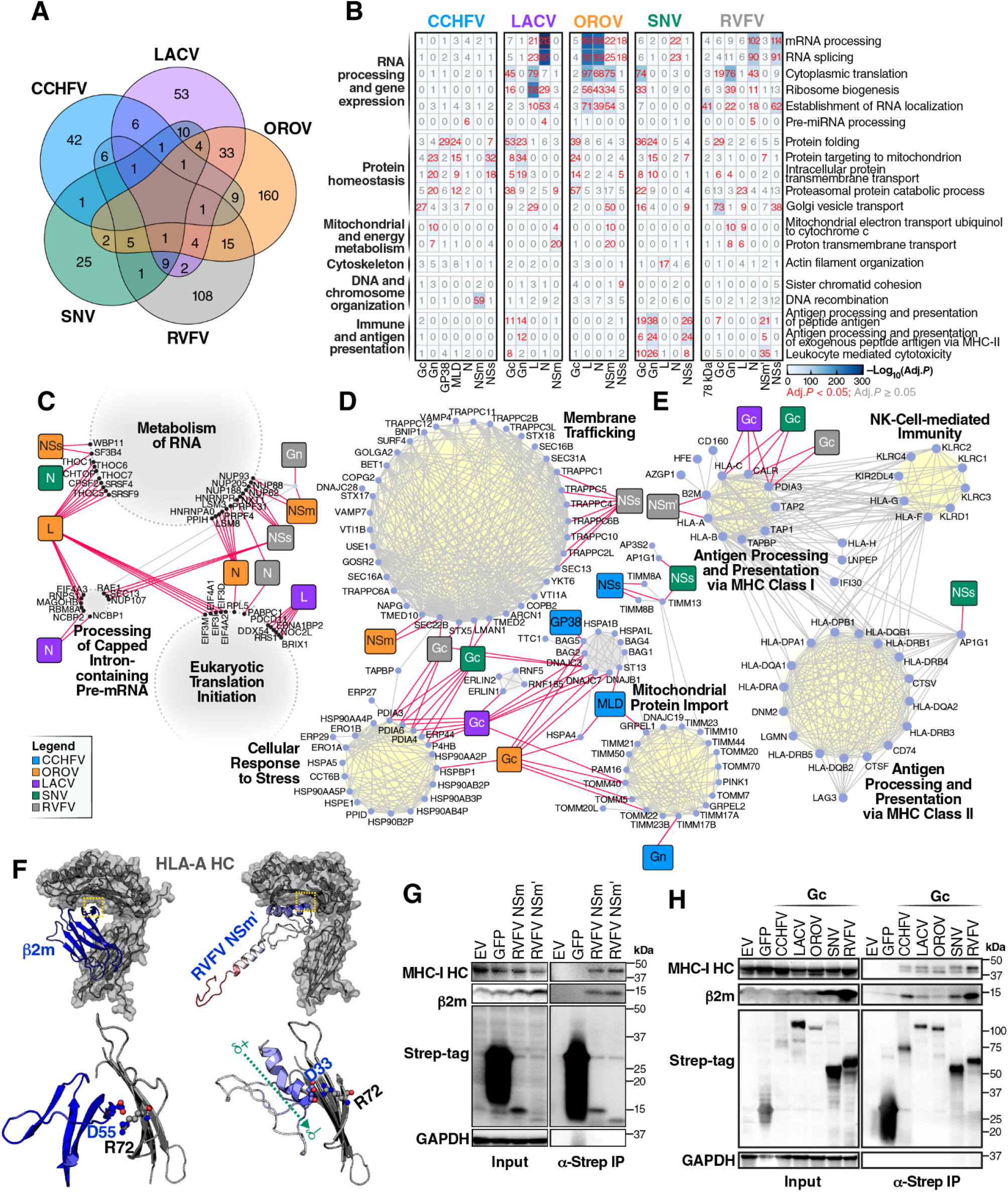
Bunyavirus–host interactions converge on conserved cellular pathways including antigen presentation. **(A)** Venn diagram representing shared and unique HC-PPIs among CCHFV, LACV, OROV, RVFV, and SNV. **(B)** Reactome network propagation analysis of HC-PPIs. Heatmap shows significantly enriched shared cellular pathways across viral proteins and viruses. Cell values indicate the number of proteins associated with each propagated pathway, and font color indicates statistical significance (red, adjusted *P* < 0.05; grey, adjusted *P* ≧ 0.05). Blue shading represents enrichment significance [−log10(adjusted P value)]. Each pathway was manually grouped into overarching functional categories based on shared biological functions. **(C–E)** Reactome network propagation subnetworks representing virus-host and host-host interactions associated with RNA processing and translation **(C)**, cellular stress, membrane trafficking, and mitochondrial protein import **(D)**, and NK-cell-mediated immunity and antigen processing and presentation **(E)**. Viral proteins are rectangles color-coded by virus and human proteins circular nodes. Virus-host interactions are red lines and host-host interactions grey lines. In **c**, only interacting host proteins are labeled for clarity. **(F)** Molecular dynamics (MD) models of HLA-A heavy chain (HLA-A HC) in complex with its native interactor β2-microglobulin (β2m; left) or RVFV NSm′ (right). Magnified interfaces (yellow dotted square) highlight a key hydrogen bond between β2m D55 or RVFV NSm′ D33 and HLA-A R72. The NSm’ helix dipole is shown as a dotted line (δ+, positive dipole; δ-, negative). **(G)** Affinity purification of Strep-tagged RVFV NSm and NSm′ with endogenous MHC-I heavy chain (HC) and β2-microglobulin (β2m). HEK293T cells were transfected with Empty Vector (EV) and Strep-tagged GFP controls, Strep-tagged RVFV NSm or NSm′ and lysed 48 h post-transfection. Representative immunoblots of input and α-Strep IP fractions for MHC-I class I HC (EMR8-5), β2m (D8P1H), and Strep-tagged (34850) viral proteins are shown. GAPDH was used as the loading control in inputs. **(H)** Affinity purification of Gc proteins from CCHFV, LACV, OROV, SNV, and RVFV with endogenous MHC-I, as in **G**. MHC-I HC was detected using HC10 HLA class I HC.

Network propagation mapping revealed how distinct viral interactions converge within the same cellular pathways **(Fig. 4C-E)**. Within RNA processing and gene expression, distinct viral proteins converged on interconnected processes spanning pre-mRNA maturation, translation, and nuclear export **(Fig. 4C)**. For example, OROV and LACV L engaged distinct components of the translation machinery, while OROV NSm and RVFV NSs targeted different nucleoporins involved in RNA export. Convergence in protein homeostasis similarly spanned protein folding, membrane trafficking, and mitochondrial import **(Fig. 4D)**, with Gc proteins showing particularly extensive connectivity. LACV, SNV, and RVFV Gc shared protein disulfide-isomerase family members PDIA3, PDIA4, and PDIA6, involved in ER protein folding and quality control, whereas OROV Gc did not. SNV and RVFV Gc additionally engaged membrane-trafficking machinery, a function not observed for the *Orthobunyavirus* Gc proteins. Mitochondrial import was targeted through distinct proteins, with OROV and LACV Gc binding the Translocase Of Outer Mitochondrial Membrane 40 (TOMM40) and CCHFV and SNV NSs targeting different components of the Tim8–Tim13 chaperone complex.

The most striking observation was bunyavirus convergence on antigen presentation via MHC-I and -II **(Fig. 4E)**, with distinct viral proteins engaging different components and steps of the pathway. LACV, SNV, and RVFV Gc engage members of the peptide loading complex (PLC), including calreticulin (CALR) and PDIA3, which participate in MHC-I folding and peptide loading^67^, while LACV and SNV Gc also directly interact with HLA-C. RVFV NSm′ alternatively interacts with β2m and HLA-A, whereas SNV NSs may impair MHC-I trafficking through its interaction with the AP-1 adaptor complex interaction **(Fig. 3C-F)**. These distinct interactions prompted us to investigate how bunyaviruses interfere with MHC-I antigen presentation.

First, we studied this convergence on MHC-I structurally. While confident Gc–HLA-C models could not be obtained, structural modeling and MD simulations supported binding of RVFV NSm′ to the β2m-binding interface of HLA-A **(Fig. 4F, S10A-D)**. In the native complex, β2m D55 forms a salt bridge with HLA-A R72 but is predicted to be protonated at physiological pH, tempering this interaction. During simulations, NSm′ formed a helix at the β2m-binding surface that positioned HLA-A R72 against NSm′ D33. Unlike β2m D55, NSm′ D33 is predicted to be unprotonated, with binding further stabilized by the helix dipole (**Fig. 4F**). NSm′ formed substantially more hydrogen bonds with HLA-A (39 ± 4) than β2m (15 ± 3) **(Fig. 10B,D)**. Together, these features suggest NSm′ could compete with β2m for the HC interface.

Next, we studied this convergence biochemically. Affinity purification of RVFV NSm′ and NSm followed by immunoblotting for HLA class I heavy chain (HC; EMR8-5) and β2m confirmed that both isoforms interact with MHC-I. Surprisingly, all bunyavirus Gc proteins also co-purified with MHC-I HC, detected with HC10 antibody but not EMR8-5 (data not shown). HC10 resolved the co-purified HLA HC into a doublet separated by 2–3 kDa, consistent with different glycan-processing states, whose relative abundance correlated with β2m recovery. RVFV, CCHFV, SNV, and LACV Gc co-purified with β2m, whereas OROV Gc recovered β2m at levels comparable to the GFP negative control and preferentially associated with the lower HLA HC band. Thus, we confirmed MHC-I engagement by diverse bunyaviral proteins while revealing that OROV Gc likely associates with less mature MHC-I species.

Finally, because SNV NSs did not directly interact with MHC-I components but could affect their trafficking through AP-1, we assessed its effect on MHC-I surface expression. Strikingly, SNV NSs reduced surface levels of all class I MHC-I isotypes **(Fig. S10E)**, demonstrating that its indirect engagement of the pathway is associated with a clear MHC-I phenotype. This finding prompted us to investigate more broadly whether the distinct interactions of bunyaviral proteins with MHC-I translate into functional impairment of antigen presentation.

### RVFV NSm and Nsm’ downregulate MHC-I and impair antigen presentation

To test whether direct engagement of MHC-I by RVFV NSm/NSm’ affects MHC-I abundance, we carried out flow cytometry using the conformation-sensitive HLA class I antibody W6/32 48 h after NSm or NSm′ expression. We found a marked reduction in surface HLA-ABC compared with untransfected and empty vector (EV) controls **(Fig. 5A)**. Notably, total MHC-I levels inversely correlated with viral protein expression **(Fig. 5B)**. RVFV NSm and NSm′ similarly reduced surface MHC-I by 36.3% and 36.9% and intracellular MHC-I by 29.3% and 35%, respectively **(Fig. 5C)**, demonstrating that both proteins downregulate mature MHC-I. Consistent with these results, MHC-I HC immunoblot revealed decreased total abundance in cells expressing NSm or NSm′ **(Fig. S10F)**. We next assessed whether these proteins affect the three classical HLA-I molecules, HLA-A, HLA-B, and HLA-C. Both viral proteins reduced isotypes, with HLA-B7 showing the strongest surface reduction, followed by HLA-C and HLA-A2 **(Fig. 5D)**. Importantly, neither NSm nor NSm′ affected surface expression of the unrelated glycoprotein CD46, indicating selective downregulation of MHC-I. Together, these results demonstrate that RVFV NSm and NSm′ selectively reduce MHC-I abundance across all three classical HLA-I isotypes.

**Figure 5.**
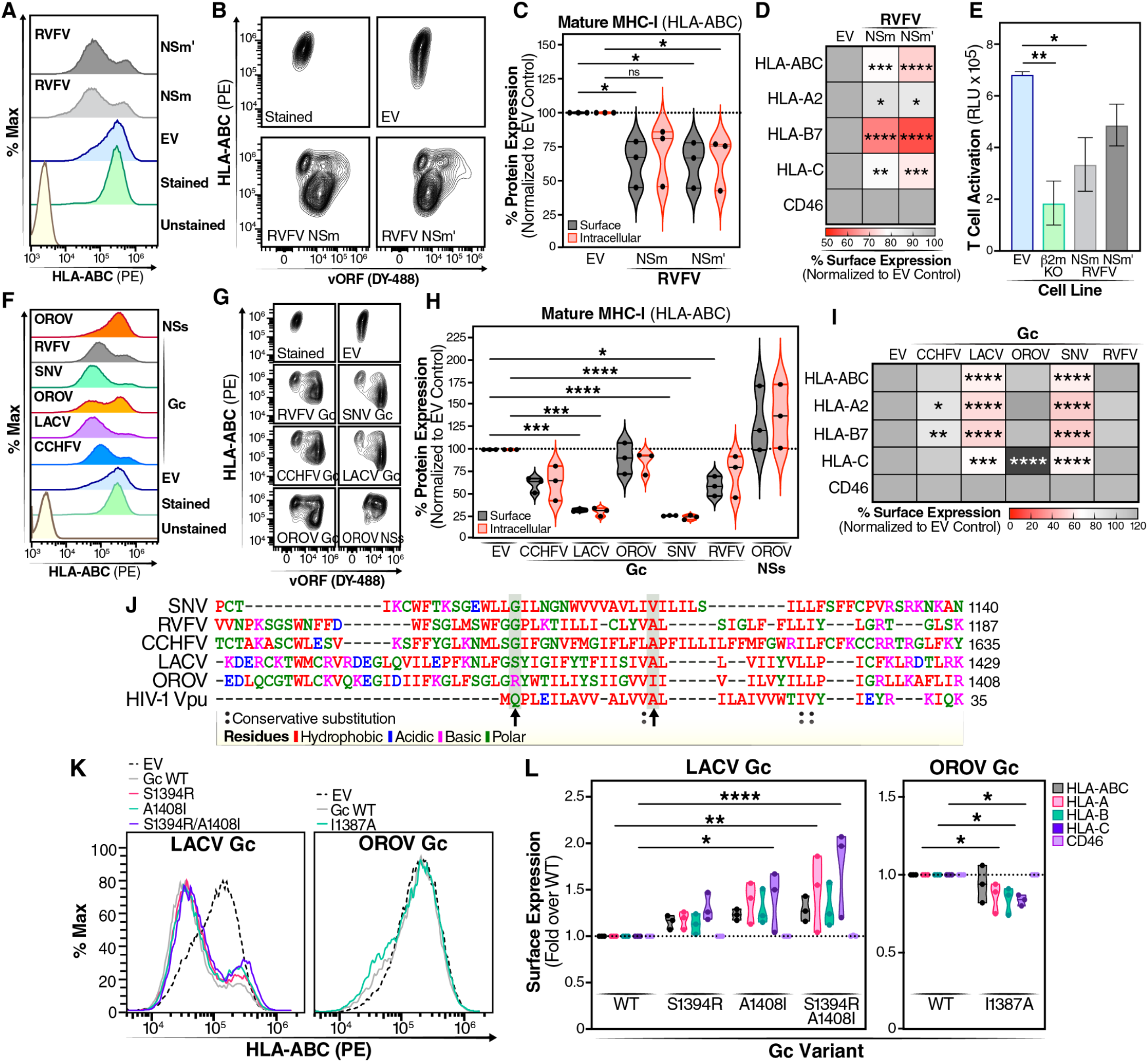
Multiple bunyavirus proteins modulate MHC-I expression. **(A)** Representative cell surface expression of mature MHC-I after RVFV NSm and NSm’ expression by flow cytometry. HEK293T cells were stained 48 h post-transfection with W6/32, an antibody (Ab) that recognizes mature MHC-I. **(B)** Representative flow-cytometry dot plot of total (surface and intracellular) expression of mature MHC-I (W6/32-PE) versus viral protein expression (anti-Strep-tag-FITC Ab). **(C)** Quantification of surface and intracellular mature MHC-I (HLA-ABC) from three biological replicates, normalized to EV control. **(D)** Quantification of surface HLA-ABC (W6/32-PE), HLA-A2 (α-HLA-A2 BB7.2 Ab), HLA-B7 (α-HLA-B7 BB7.1 Ab), HLA-C (α-HLA-C DT9 Ab), and CD46. HEK293T cells were stained 48 h post-transfection and normalized to EV. **(E)** T-cell activation assay using NY-ESO-1-expressing A375 cells stably expressing RVFV NSm, NSm′, or EV, with β2m-knockout cells as a positive control. Cells were co-cultured 1:1 with NY-ESO-1-specific T-cell receptor (TCR), NF-Kß NanoLuc reporter Jurkat cells for 24 h. The graph represents the mean of specific relative light units (RLUs) from three independent experiments performed in triplicate after background subtraction of unstimulated T cells. Error bars indicate sem. **(F–G)** Representative flow-cytometry analysis of mature MHC-I surface expression **(F)** and total mature MHC-I relative to viral protein expression **(G)**, as in **A–B**. **(H)** Quantification of surface and intracellular MHC-I levels, as in **C**. **(i)** Quantification of surface HLA-ABC, HLA-A2, HLA-B7, HLA-C, and CD46 as in **D**. **(J)** Amino acid sequence alignment of Gc proteins from CCHFV, LACV, OROV, RVFV, and SNV with HIV-1 Vpu. Residues are color-coded by physicochemical properties; evaluated residues are marked with arrows and conservative substitutions by colons (:). **(K)** Representative flow-cytometry analysis of mature MHC-I surface expression in cells expressing wild-type Gc (WT) or LACV and OROV Gc variants. **(L)** Quantification of surface HLA-ABC, HLA-A2, HLA-B7, HLA-C, and CD46 expression for the indicated LACV Gc (left) and OROV Gc (right) variants. Data represent fold changes from three independent transfections, normalized to the respective WT Gc after isotype-control subtraction. Statistical analyses significance was assessed using One-way (d,e,i,l) or two-way (c,h) ANOVA with Dunnet’s multiple comparison test and is indicated as * p ≤ 0.05; ** p ≤ 0.01; *** p ≤ 0.001; **** p ≤ 0.0001. Normality tests were performed to confirm Gaussian residues. At least three independent biological replicates are represented in each graph with statistics.

Next, we determined whether MHC-I downregulation translates into impaired antigen-specific T cell recognition. We stably transduced A375 cells, which express the cancer-testis antigen New York esophageal squamous cell carcinoma 1 (NY-ESO-1), with EV, RVFV NSm, or NSm’. In parallel, we engineered Jurkat T cells to express a NY-ESO-1-specific T cell receptor (TCR) and an NF-κB NanoLuc reporter of TCR activation. RVFV NSm significantly reduced T cell activation by approximately 49% relative to EV controls, similar to β2m-knockout (KO) A375 cells, whereas NSm′ produced a more modest 29% reduction **(Fig. 5E)**. Thus, RVFV NSm and, to a lesser extent, NSm′ functionally impair MHC-I-dependent antigen presentation and T cell recognition.

### Bunyavirus Gc glycoproteins target MHC-I through determinants in the transmembrane region

Next, we determined whether Gc expression also affects MHC-I levels. Whereas LACV, SNV, RVFV, and CCHFV Gc reduced mature MHC-I surface levels, OROV Gc showed only a modest effect and OROV NSs, our negative control, had no effect **(Fig. 5F)**. MHC-I abundance inversely correlated with Gc expression **(Fig. 5G)**. SNV and LACV Gc showed the strongest reduction both on surface and intracellular levels (75% and 70%, respectively) **(Fig. 5H)**, exceeding known viral MHC-I downregulators Human cytomegalovirus virus (HCMV) US10 and US11^68^ and Herpes simplex virus 1 (HSV-1) ICP47^69^, and similar to Kaposi’s sarcoma virus (KSHV) K3 and K5^70^ **(Fig. S10G,H)**. RVFV and CCHFV Gc showed intermediate phenotypes (〜60% surface and 〜68% intracellular reduction), whereas OROV Gc did not significantly reduce MHC-I (less than 10% reduction) **(Fig. 5H)**. Gc proteins also differed in HLA-I isotype specificity **(Fig. 5I)**. LACV and SNV Gc significantly reduced surface expression of all subtypes, whereas CCHFV and RVFV Gc showed modest effects on HLA-A2 and HLA-B7. Strikingly, OROV Gc not only failed to reduce HLA-A2 and HLA-B7 but significantly increased surface HLA-C to 180% over EV, suggesting that OROV Gc binds HLA-C but does not downregulate it.

Given the association between bunyavirus Gc proteins and HLA-C **(Fig. 2)**, we asked whether Gc might share features with other viral proteins targeting HLA-C. HIV-1 Vpu downregulates HLA-C, with residues within and proximal to its transmembrane (TM) domain contributing to this activity^71,72^. Sequence alignment revealed that the Vpu TM region aligned with bunyavirus Gc TM regions **(Fig. 5J),** leading us to hypothesize that this protein region contributes to Gc-mediated MHC-I downregulation. Notably, two positions previously implicated in Vpu-mediated HLA-C regulation differed between OROV Gc and the MHC-I-downregulating Gc proteins. OROV Gc contains a bulky, positively charged arginine at position 1373, whereas the other Gc proteins contain a smaller polar residue at the corresponding membrane-proximal position. Within the TM domain, OROV Gc contains an isoleucine at position 1387, whereas the other Gc proteins encode alanine or valine. We therefore tested whether these residues contribute to the differential MHC-I-downregulating activity of OROV and its closest relative, LACV Gc.

We introduced the corresponding OROV residues into LACV Gc and reciprocal substitutions into OROV Gc. LACV Gc A1408I, and to a lesser extent S1394R, partially restored surface HLA-ABC **(Fig. 5K,L)**. The double mutant showed the strongest restoration, particularly for HLA-C **(Fig. 5L, left panel)**. Conversely, OROV Gc I1387A specifically enhanced downregulation of all HLA subtypes without affecting CD46 **(Fig. 5L, right panel)**, whereas R1373S had no detectable effect (data not shown). Thus, reciprocal substitutions at the intramembrane position shifted MHC-I-downregulating activity of LACV and OROV Gc in opposite directions, whereas the membrane-proximal position in LACV contributed primarily in combination with the intramembrane substitution. Although these substitutions did not fully exchange their phenotypes, our results suggest that the Gc TM region is partly responsible for MHC-I downregulation and that sequence variation within this region contributes to differential activity of bunyavirus Gc proteins.

### The bunyavirus interactome nominates broad-spectrum antiviral compounds

Next, we screened the 649 HC-PPIs *in silico* for host factors targeted by compounds approved or in late-stage clinical development **(Fig. 6A)**. Virus–host PPI mapping has enabled the identification of host-directed antiviral (HDA) candidates against IAV^32^, flaviviruses^26^, and SARS-CoV-2^73^. Notably, identification of eEF1A in the SARS-CoV-2 interactome led to clinical evaluation of its inhibitor plitidepsin as an antiviral^74,75^.

**Figure 6.**
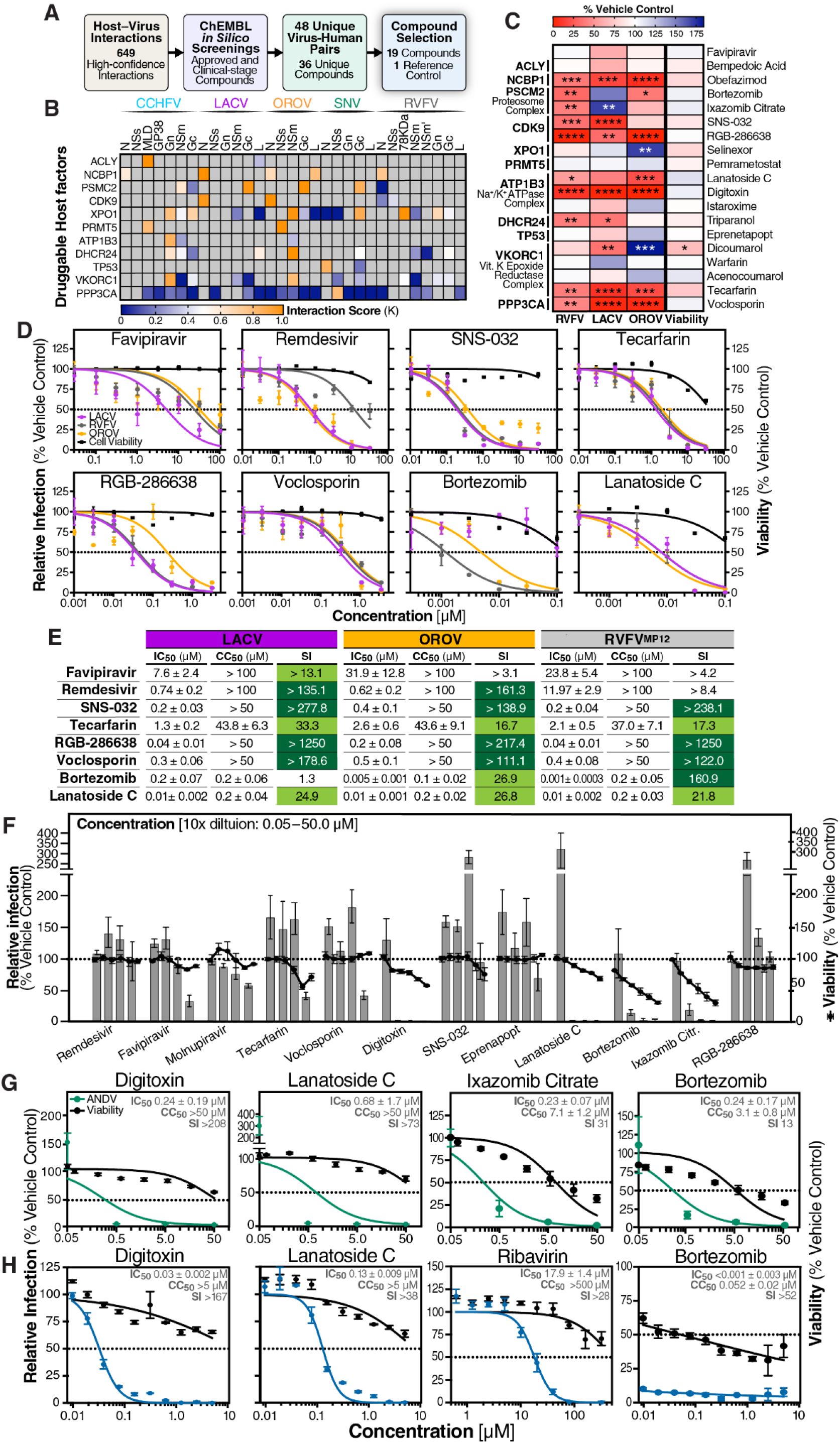
Interactome-guided drug screening identifies antiviral compounds against bunyaviruses. **(A)** Schematic of the PPI-based *in silico* compound screening and selection workflow. **(B)** Heatmap of druggable host factors and their interactions with viral proteins across bunyaviruses. Color shading indicates interaction score (K). Grey indicates interactions not detected in the AP-MS dataset. **(C)** Antiviral and cell-viability single-dose screening of the selected compounds against LACV, OROV, and RVFV. Heatmap shows infection and cell viability as percentages relative to vehicle control from three independent experiments in triplicate. Compounds are displayed next to their targeted host factors and protein complexes. A549 cells were treated with compounds for 2 h prior to infection, and antiviral activity was evaluated by plaque assay (LACV and OROV) or flow cytometry (RVFV MP12-GFP). Cytotoxicity was evaluated by CellTiter-Glo. **(D)** Dose–response antiviral analysis of selected compounds against LACV, OROV, and RVFV (MOI = 0.1) and cell viability in infected A549 cells. Dotted lines indicate 50% infection relative to vehicle control. **(E)** Half-maximal inhibitory concentration (IC50), half-maximal cytotoxic concentration (CC50), and selectivity index (SI) values calculated from **D**. **(F)** ANDV antiviral activity and cell viability at the indicated concentrations. VeroE6 cells were treated for 2 h and infected with ANDV (MOI = 0.1). At 48 hpi, cells were lysed, viral RNA was quantified by RT-qPCR, and values were normalized to DMSO vehicle control. Data represent two independent experiments performed in duplicate. Viability was measured by standard CellTiter-Glo assay. **(G)** Dose–response analysis of selected compounds from **F**. IC_50_, CC_50_, and SI are indicated. **(H)** Dose–response analysis of selected compounds and the positive control ribavirin against CCHFV (MOI = 0.1) in Huh-7.5 cells. Infection was quantified by CCHFV N immunostaining at 24 h post-infection and viability by nuclei counts relative to vehicle control. Data represent three independent experiments in triplicate; IC50, CC50, and SI values are indicated. Statistical significance in **(c** was tested for normality and assessed by one-way and two-way ANOVA for cell viability and infection, respectively and is indicated as: * p ≤ 0.05; ** p ≤ 0.01; *** p ≤ 0.001; **** p ≤ 0.0001. Curve-fitting in either a standard [inhibitor] vs. normalized response for d and e and a [inhibitor] vs. normalized response - variable slope for h.

We identified 36 unique compounds from 48 virus–human interaction pairs and selected 19 that target 11 host factors **(Table S2).** We also included favipiravir and remdesivir, nucleoside analogues with anti-bunyaviral activity^76,77^. Given the observed bunyavirus pathway-level convergence, we reasoned that the absence of a detected HC-PPI may not preclude functional convergence and therefore tested each compound across all bunyaviruses, independently of their corresponding virus HC-PPI **(Fig. 6B)**, to uncover shared pharmacological vulnerabilities.

We first tested compounds against RVFV, LACV and OROV at single concentrations based on cytotoxicity data in A549 cells **(Fig. 6C)**. Remarkably, 56% of the compounds significantly reduced infection of at least one virus, with five compounds (obefazimod, RGB-286638, digitoxin, tecarfarin, and voclosporin) inhibiting all three without affecting cell viability. Selinexor (XPO1) and dicoumarol (VKORC1) enhanced OROV infection, highlighting virus-specific effects of host-factor perturbation. Not all compounds targeting the same host factor or complex affected viral replication similarly: Among Na⁺/K⁺-ATPase inhibitors, digitoxin and lanatoside C showed antiviral activity, while istaroxime was largely inactive; similarly, next-generation vitamin K antagonist blood thinner tecarfarin inhibited all three viruses, whereas warfarin and acenocoumarol showed limited or enhancing activity. Together, these results highlight both the value and limitations of interactome-guided compound selection and the need for experimental validation.

We next determined potency (IC_50_), cytotoxicity (CC_50_) and selectivity index (SI) for the promising compounds **(Fig. 6D,E)**. CDK9 inhibitors RGB-286638 and SNS-032 inhibited all three viruses at submicromolar concentrations, with SIs comparable to or exceeding remdesivir **(Fig. 6E)**. We confirmed binding of LACV and OROV N to host CDK9 by co-immunoprecipitation **(Fig. S11B).** Viral N expression reduced CDK9 association with the 7SK snRNA inhibitory complex components MEPCE and LARP7. CDK9 knockdown, but not cyclin T1 (CCNT1) neuroblastoma significantly reduced OROV infection in neuroblastoma SH-SY5Y cells and showed a slight trend in Huh-7.5 hepatoma cells **(Fig. S11C-E)**. The calcineurin inhibitor voclosporin showed submicromolar activity against all three viruses with a favorable selectivity profile (SI>100). Tecarfarin displayed low-micromolar antiviral activity (IC₅₀, 1.3–2.6 µM), with CC₅₀ values of 37–44 µM. Furthermore, lanatoside C, a cardiac glycoside used to treat congestive cardiac failure and arrhythmia, was potent against all three viruses (IC₅₀ 10 nM) but had a narrower cytotoxicity window (CC50, ∼0.2 µM). Interestingly, the proteasome inhibitor bortezomib strongly inhibited OROV and RVFV (IC_50_ 5 and 1 nM, respectively), but not LACV. Notably, these compounds retained antiviral activity against RVFV in Vero cells, supporting activity across distinct cellular backgrounds **(Fig. S11A)**. These results identified several compounds with activity across RVFV, LACV, and OROV, prompting us to test more divergent bunyaviruses.

To assess pan-bunyaviral potential, we tested CCHFV and ANDV, both highly pathogenic bunyaviruses on the World Health Organization (WHO) priority pathogen list^78^. Screening in VeroE6 cells against ANDV CHI-7913 revealed activity of digitoxin and lanatoside C (Na⁺/K⁺-ATPase inhibitors) and ixazomib and bortezomib (proteasome inhibitors), whereas voclosporin reduced extracellular ANDV RNA only at 50 µM **(Fig. 6F)**. Tecarfarin also reduced ANDV RNA at 50 µM but was cytotoxic at this concentration; however, additional testing in human A549 cells with ANDV Chile-9717869 confirmed antiviral activity at 10 µM, with reduced viral protein expression and replication without apparent cytotoxicity **(Fig S11F-H)**. Remdesivir, favipiravir, and molnupiravir showed little to no activity against ANDV CHI-7913. CDK9 inhibitors RGB-286638 and SNS-032 were inactive, consistent with the absence of CDK9 from the hantavirus interactome **(Fig. 6B, Fig. S11B)**. Curve-fitting analysis confirmed submicromolar activity of digitoxin, lanatoside C, ixazomib, and bortezomib, with SI values of >208, >73, 31 and 13, respectively **(Fig. 6G)**. Strikingly, digitoxin, lanatoside C, and bortezomib also potently inhibited CCHFV at low nanomolar concentrations (IC₅₀, 32, 129, and <10 nM, respectively), ∼100- to 20,000-fold more potently than ribavirin, establishing pan-bunyaviral activity across highly divergent families **(Fig. 6H)**.

Together, these findings identify clinically advanced compounds with potent pan-bunyaviral activity across pathogenic human viruses. More broadly, our findings demonstrate the power of comparative virus–host interactomics to uncover pharmacologically actionable host vulnerabilities, enabling the rational discovery of broad-spectrum antivirals against known and future emerging bunyaviruses.

## Discussion

In this study, we generated a high-confidence comparative PPI map across five emerging human-pathogenic bunyaviruses to define conserved and virus-specific host interactions and identify shared host dependencies and druggable host factors across *Bunyaviricetes*. Among the identified 649 HC-PPIs, 78% were enriched for a single virus and none were shared by all five **(Fig. 4A)**. Despite this limited PPI conservation, pathway analysis revealed convergence on RNA metabolism and translation, protein homeostasis, intracellular trafficking, mitochondrial function, and immune regulation **(Fig. 4B-E)**. This is consistent with comparative studies of flaviviruses, coronaviruses, and viral immune modulators, which have evolved alternative strategies to target common biological processes^25–27^. Our findings extend this principle to the *Bunyaviricetes* class and strengthen the notion that viral convergence occurs at the level of cellular pathways.

Previous proteomic studies provide important benchmarks for our comparative map. We recovered well-established RVFV NSs interactions, including TFIIH, SCF ubiquitin-ligase machinery and its substrate PKR, and nuclear pore components Nup98 and RE1^15,16,47–49^. We extended the NSs interactome to CCR4–NOT, TRAPP II, and GATOR2 complexes **(Fig. 2B)**. GATOR2 and the NPC share Sec13 and related β-propeller–α-solenoid structural features linked to an ancestral protocoatomer, suggesting that RVFV NSs recognizes shared structural features across functionally distinct complexes^79,80^. Conversely, although only three high-confidence CCHFV Gn/Gc interactors (SLC7A1, VAMP2, TUBB2A) overlapped with Dai *et al*.^23^, we detected 80% of their identified interactors, including HAX1, although 73% fell below our stringent thresholds. Differences between the two studies likely reflect differences in protein tagging, expression, and processing of the M polyprotein. Whereas they expressed N-tagged Gn and C-tagged Gc from the GPC, we expressed individual C-tagged M-segment products. Thus, a subset of their identified interactors may bind accessory proteins MLD, GP38, or NSm. In fact, TUBB2A specifically interacted with GP38 but not Gn or Gc. Together, our study supports the biological relevance of our AP–MS map, while indicating that experimental context, construct design, and analytical strategy can strongly influence the identification of HC-PPIs. Of note, HEK293T cells provided a common framework for comparative proteomics but they may not fully recapitulate viral tissue tropism. Given the distinct tropisms of bunyaviruses, validation of selected interactions in physiologically relevant cell types will help establish their relevance during infection.

Integrating proteomics with structural modelling allowed us to infer potential mechanisms for several interactions **(Fig. 3)**. Viruses engage AP-1 through distinct strategies, which may be relevant here^58^. HIV-1 recruits functional AP-1 through Nef–μ1 and Vpu–γ/σ1 interactions to promote degradation of MHC-I and tetherin, respectively^81–83^. Conversely, murine cytomegalovirus (MCMV) m154 perturbs AP-1 itself, altering immune-ligand trafficking and impairing NK and CD8⁺ T-cell responses *in vivo*^84,85^. SNV NSs interacts with the adaptor complex through the µ1 subunit **(Fig. 2B, S9D)** in a configuration incompatible with the native conformation **(Fig. 3C-F)** and thereby reduces MHC-I surface expression **(Fig. S10E)**. Thus, SNV NSs may destabilize AP-1 through a mechanism resembling MCMV m154^84,85^ or may interfere with AP-1 assembly. Importantly, Rönnberg et al. also identified by yeast two-hybrid interactions of New World hantaviruses Tula virus (TULV) and Puumala virus (PUUV) NSs with AP1M1^22^, strongly suggesting that AP-1 disruption may represent a conserved immune-modulatory strategy among hantaviruses.

We also found that SNV N associates with the CIA targeting complex **(Fig. 2B)** and is predicted to mimic the CIAO2B–CIAO1 interface **(Fig. 3G-J)**. This interaction suggests two potential interpretations. CIA-dependent Fe–S delivery supports DNA replication and repair, and protein synthesis^86^ as well as viperin antiviral activity, among the most strongly upregulated immune genes in endothelial cells infected with SNV, ANDV, and HTNV^61,87^. SNV N could therefore interfere with cellular or antiviral Fe–S-dependent functions. Alternatively, N might hijack CIA to deliver Fe–S clusters to viral proteins, as described for other viruses^88–90^. Conservation of the predicted interface in ANDV **(Fig. S9E)** suggests that either mechanism could represent a hantavirus-associated strategy.

Our results also provide a molecular explanation for the long-standing anti-apoptotic activity of RVFV NSm. The shared C-terminal region of RVFV NSm and NSm′ binds Bax with micromolar affinity and is predicted to occupy its canonical BH3-binding groove. This links the previously described anti-apoptotic region of NSm^63,64^ to a direct molecular target in the mitochondrial apoptotic pathway. Together, these findings illustrate how integrating proteomics and structural prediction can translate interaction discovery into molecular mechanisms, both uncovering new functions for poorly characterized proteins such as SNV NSs and N and providing a mechanistic basis for well-known phenotypes such as the anti-apoptotic activity of RVFV NSm.

A new and broad convergence in our dataset was antigen presentation, targeted independently by three unrelated bunyavirus protein classes **(Fig. 4)**. SNV NSs, RVFV NSm and NSm′, and all tested bunyavirus Gc proteins, except OROV Gc, reduced MHC-I cell surface expression **(Fig. 5A-I, S10E)**. RVFV NSm and NSm’ also impaired antigen-specific T-cell activation **(Fig. 5e)**, demonstrating impaired adaptive immune recognition. MD simulations suggest that RVFV NSm′ (and likely NSm) bind the MHC-I HC at a similar β2m-binding interface **(Fig. 4F)**. Unlike SARS-CoV-2 ORF7a, which mimics β2m through an Ig-like fold, RVFV NSm’ forms a short N-terminal helix that partly overlaps with the β2m binding interface, suggesting mimicry of a local β2m interaction surface rather than the β2m fold. Because NSm and NSm′ co-purified with both MHC-I heavy chain and β2m, binding may not require displacement of β2m. NSm/NSm′ downregulated cell surface expression of multiple HLA allotypes and reduced total HLA HC abundance while leaving the unrelated surface protein CD46 unaffected **(Fig. 5E-F)**, supporting selective disruption of MHC-I rather than generalized impairment of cell-surface trafficking.

Bunyavirus Gcs appear to regulate MHC-I through a distinct route than from RVFV NSm/NSm′. Although all tested Gcs associated with HLA HC **(Fig. 4H)**, OROV Gc mostly bound unglycosylated HC and did not co-purify detectable β2m, suggesting interaction with unassembled or misfolded HLA HCs. Whether these species represent an intermediate before assembly or a form undergoing degradation remains unclear. Notably, OROV Gc also lacked interactions with lectin-chaperone and ERAD machinery engaged by MHC-I-downregulating

Gcs, including calnexin (CANX), calreticulin (CALR) and ERp57 (PDIA3), and SEL1L–HRD1 ER-associated degradation (ERAD) machinery components **(Fig. 2)**. Because calreticulin and ERp57 also participate in the MHC-I peptide-loading complex, these interactions suggest that Gc perturbs MHC-I maturation and quality control, potentially coupling impaired assembly to SEL1L–HRD1-dependent ERAD, as described for HCMV US9-mediated degradation of MICA^91^. Alternatively, Gc could act directly on MHC-I HC, analogous to HCMV US2 and US11, which promote their dislocation and proteasomal degradation^68,92^. Future studies will focus on understanding the molecular mechanism of Gc-driven MHC-I downregulation within the context of M-encoded GPC. The introduction of LACV-like transmembrane substitutions partly enhanced MHC-I downregulation by OROV Gc, whereas reciprocal substitutions mildly impaired LACV Gc activity without affecting CD46 surface levels, implicating the transmembrane region of Gc in MHC-I regulation, as previously shown for HIV-1 Vpu^72^. Thus, variation within this region may contribute to differential MHC-I regulation among bunyaviruses.

Reducing MHC-I limits CD8⁺ T cell recognition but can increase NK cell missing-self recognition, particularly through loss of inhibitory HLA-C signalling^93^. This creates an evolutionary trade-off: escape from CD8⁺ T cell recognition comes at the cost of increased NK cell activation. This balance may be particularly relevant to hantavirus pathogenesis, where strong CD8+ T and NK cell responses accompany infection but viral mechanisms that tune these responses remain incompletely defined. For SNV, Gc might strongly reduce MHC-I expression while NSs–AP-1 interaction could perturb the trafficking of other activating immune ligands, suggesting coordinated manipulation of T and NK cell surveillance.

Finally, our interactome-guided drug screen revealed that pathway-level convergence can translate into shared pharmacological vulnerabilities across *Bunyaviricetes*. Digitoxin and lanatoside C were active across all tested viruses, including CCHFV and ANDV, in line with antiviral activity of digoxin against Bunyamwera virus (BUNV)^94^ and Na⁺/K⁺-ATPase as a potential broad-spectrum antiviral vulnerability **(Fig. 6)**. Similarly, proteasome inhibitors bortezomib and ixazomib, previously shown to restrict RVFV and related arboviruses^95,96^, were potent against all tested viruses except LACV, where proteasome inhibition instead enhanced infection **(Fig. 6B–H)**, showing that pathway convergence does not necessarily imply equivalent dependence on its activity. Other notable hits included voclosporin and tecarfarin, which inhibited RVFV, LACV and OROV and have not previously been described as bunyavirus antivirals **(Fig. 6B–F)**. Because compounds were identified through virus–host interactions, antiviral activity could be linked to candidate host targets and pathways. CDK9 exemplified this connection: OROV and LACV N associated with CDK9 and displaced MEPCE and LARP7 from the inhibitory 7SK complex, while CDK9 depletion reduced OROV infection in neuronal cells**(Fig. 6B, S11B-E)**; conversely, ANDV lacked both the interaction and drug sensitivity **(Fig. 6B,H)**. Overall, the high proportion of antiviral hits, including compounds active across phylogenetically distant bunyaviruses, demonstrates the power of integrating comparative proteomics with pharmacological screening to identify mechanistically informed antiviral targets.

Overall, our comparative proteomic and structural analyses reveal that, across *Bunyaviricetes*, viral replication and immune evasion rely less on conserved individual virus–host interactions than on recurrent engagement of shared host pathways. This evolutionary convergence represents a double-edged sword: it enables diverse bunyaviruses to solve common cellular challenges through different molecular mechanisms but exposes their critical dependence on a constrained set of host pathways—an Achilles’ heel that can be pharmacologically exploited to develop novel pan-bunyaviral therapeutic strategies.

## Resource availability

### Materials availability

Bunyavirus strep-tagged viral proteins will be deposited on Addgene or provided upon request. Other resources generated in this study are available upon request as of the date of publication.

### Data and code availability

The mass spectrometry proteomics data have been deposited to the ProteomeXchange Consortium via the PRIDE partner repository with the dataset identifier PXD087671. The access token for reviewers is bwHBjwWYh5Af. Random walk with restart (RWR) algorithm workflow has been submitted to ArXiv (PMID: 42856721) and can be found in the GitHub repository, https://github.com/BouhaddouLab/MONeP-Multi-Omics-NetworkPropagation.

## Acknowledgments

We thank the Ott laboratory for sharing reagents and expertise and for their valuable feedback during the preparation of this manuscript. We are grateful to Veronica Fonseca, Lydia and Alia Aguilar for administrative support, Dr. Francoise Chanut for editorial assistance, and John Carroll for graphical support. We thank Mauricio Montano for his management and assistance at the Gladstone Infectious Disease Institute BSL2 and BLS3 facilities. We thank Charles Rice and Karl-Klaus Conzelmann for providing Huh-7.5 and BSR-T7/5, Natasha Tilston-Lunel for rOROV, rOROVM-ZsG, and Michael Diamond for RVFV MP12-GFP. We thank Friedemann Weber for sharing reagents. The following reagent was obtained through BEI Resources, NIAID, NIH: La Crosse Virus, 6716-05, NR-51643; Crimean-Congo Hemorrhagic Fever virus (CCHFV) strain Ibr10200, NR-37381; OROV isolate 240023, NR-59930. The following reagent was obtained from the Joel M. Dalrymple – Clarence J. Peters USAMRIID Antibody Collection through BEI Resources, NIAID, NIH: Monoclonal Anti-Crimean-Congo Hemorrhagic Fever Virus Nucleocapsid Protein, Clone 9D5 (produced in vitro), NR-40270. We thank Kevin Pastores, Jane Srivastava and the Gladstone Flow Cytometry Core for technical support. We thank Gustavo Vasen for discussion and scientific support. Further, we gratefully acknowledge support from the Michael Hulton Center for HIV Cure Research.

## Funding

Data for this manuscript were generated in the Gladstone Institutes Flow Cytometry Core (RR028962) and is partially supported by the James B. Pendleton Charitable Trust and DARPA. F.J.Z-B is partially supported by amfAR Mathilde Krim fellowship 0783-78-RKRL and F.J.Z-B., V.P-C., and L.S. by CHRP Basic Biomedical and Translational Science Discovery Initiative award H26BD10179. B.S. and Y.W were funded by US NIGMS grant R35GM12248. M.B. received support from National Institute of Health (NIH) grant R35GM160071; Cellular and Molecular Biology T32 at UCLA (NIH-NIGMS T32GM145388) to D.M.W, and the Microbial Pathogenesis Training Grant (MPTG NIH-NIAID T32AI007323) to Y.D and D.M.W. This work was funded by NIH grants R35GM151256 to I.E, R35GM163550 to A.S., and NIAID U19 AI135990 to I.E. and A.S. Work performed at BSL-4 at the NEIDL was supported by NIH grant UC7AI095321. A.B-V., Y.A., and E.F-L. were funded by Avanza UC AV25154, Programa de Inserción Académica UC2024, ANID Fondecyt 11261435 and SENTINET CIN250062. In addition, Y.A. received support from Agencia Nacional de Investigación y Desarrollo (ANID) FONDEDCYT Regular 1230718. This work was supported by NIH grants R01AI169850 and R01AI161765 to G.K.A. M.O. received support from NIH/NHLBI-R25HL121037, the James B. Pendleton Charitable Trust, Hellmann Foundation, and the Gladstone Institutes. M.O. is a Biohub, San Francisco, Investigator and the Nick and Sue Hellmann Distinguished Professor.

## Author Contributions

The study was conceived by F.J.Z-B, J.B., N.J.K., and M.O. Molecular cloning was performed by F.J.Z-B, C.V-S., S.D., and J.H. Cell culture was performed by F.J.Z-B., C.V-S., S.K., V.P-C. Affinity purification, sample processing, and peptide search was carried out by J.B., H.P. Data processing was performed by H.P., Y.Z. Network generation and annotation was carried out by Y.Z., J.B., H.P. Network propagation was led by M.B. and performed by Y.D. and D.M.W. Structural modelling and molecular dynamics was led by A.S. and I.E. and performed by N.S. and K.H., flow cytometry analysis was performed by F.J.Z-B, V.P-C., and S.F. Bunyavirus infection studies were led by R.A.D., J.A., V.A., G.K,A., M.O., and performed by F.J.Z-B, H.L.S., S.K., A.B-V., J.K., A.K.Z., and E.F-L. Expression and biochemical characterization of RVFV NSm and Bax were performed by U.S-G. and A.W. Co-immunoprecipitation and T cell activation studies were done by Z.L. and L.S., respectively. *In silico* drug screening was performed by Y.W. under the supervision of B.K.S. Figures were prepared by F.J.Z-B., J.B., and H.L.S. The Supplementary Information was assembled by F.J.Z-B and S.K. The original manuscript was prepared by F.J.Z-B. with the support of S.K. and M.O. The work was supervised by D.L.S., D.W.L., B.K.S., V.A., A.S., I.E., M.B., G.K.A., N.K., and M.O.

## Declaration of Interest

M.O. is a co-founder of DirectBio, Inc and on the SAB for Invisishield Technologies LTD. N.J.K. has monetary and/or stock compensation with the following companies: GEn1E Lifesciences, Maze Therapeutics, Mreza Therapeutics, Rezo Therapeutics, and Tenaya Therapeutics.

## Declaration of generative AI and AI-assisted technologies in the writing process

The authors used ChatGPT (OpenAI) and Claude (Anthropic) large language models (LLMs) to assist with language refinement, editing and clarity of the text. All AI-assisted content was reviewed and edited by the authors, who take full responsibility for the content of the final manuscript.

## Methods

### Cell lines

HEK293T cells (CRL-3216, ATCC) were maintained under 37 °C, 5% CO_2_ standard culture conditions in Dulbecco’s modified eagle medium (DMEM) (10-017-CV, Corning) supplemented with 1X Non-essential amino acids (NEAA) (11140050, Gibco), 2 mM L-glutamine, and 1X penicillin/streptomycin (25-005-CI, 30-002-Cl, Corning) and containing 10%, Serum Plus™ II Medium Supplement (14009C; Sigma-Aldrich). SH-SY5Y cells were a gift of Nevan Krogan. Vero (ATCC, CCL-81) and SH-SY5Y and were grown in DMEM media with 10% heat-inactivated BenchMark^TM^ Fetal Bovine Serum (FBS) (100-106-500, GeminiBio), NEAA, L-glutamine, and penicillin/streptomycin at 37 °C and 5% CO2. BSR-T7/5 cells, a BHK-21-based cell line stably expressing T7 RNA polymerase^97^, were additionally maintained with 0.6 mg/mL of G418 (Geneticin; Invitrogen) Huh-7.5 cells were kindly provided by Charles M. Rice and grown with previous media mixture with the addition of 10 mM HEPES and 1X GlutaMAX^TM^ (15630080, 35050061, Gibco) under standard conditions. African green monkey kidney VeroE6 cells were obtained from ATCC (CRL-1586) and maintained in Dulbecco’s Modified Eagle Medium (DMEM) (Gibco 11965092) supplemented with 10% fetal bovine serum (Sigma F2242), non-essential amino acids (Corning 25025CI), Glutamax (Gibco 3505061), Penicillin/Streptomycin (Gibco 15140122), sodium pyruvate (Corning 25000CI), and HEPES buffer (Corning 25060CI). Human lung adenocarcinoma alveolar basal epithelial A549 cells were obtained from ATCC (CCL-185) and maintained in DMEM:F12 media (Gibco 11330032) supplemented with 10% fetal bovine serum and Penicillin/Streptomycin. A375/RFP/CD19 were a gift of Zachary Steinhart and maintained in RPMI 1640 supplemented with 10% FBS, NEAA, L-glutamine, and penicillin/streptomycin at 37 °C and 5% CO2. Jurkat cell Clone E6-1 was obtained from ATCC (TIB-152) and maintained as A375/RFP/CD19.

### Virus strains

La Crosse Virus (LACV) strain 6716-05 was obtained from BEI resources (NR-51643). Recombinant Oropouche virus (rOROV) and rOROV-MZsG strain BenAn199991 have previously been described^98,99^. LACV strain 6716-05 and rOROV-ZsG were amplified in VeroE6 cells. OROV isolate 240023 for antiviral testing was obtained from BEI resources (NR-59930) and propagated in VeroE6 cells. MP12-GFP was provided by M. Diamond (WUSM), propagated in VeroE6 cells and collected 3 days post-infection (dpi). LACV/human/1960 was obtained from ATCC (VR-1834) and propagated in VeroE6 cells. Viral titer was identified through fluorescent foci-forming assay (MP12-GFP), TCID50 (rOROV-ZsG), or standard plaque assay (LACV and OROV) using 1% methylcellulose overlay on VeroE6 cells. Andes Hantavirus (ANDV) human isolate CHI-7913^100^ was obtained from Public Health Institute of Chile, propagated in VeroE6 cells and collected 3–5 dpi. Virus stocks were titered by flow cytometry using an anti-ANDV N monoclonal antibody^101^. ANDV Chile-9717869 strain was originally isolated from an infected long-tailed pygmy rice rat (Oligoryzomys longicaudatus) and obtained from Dr. Heinz Feldmann (NIH/NIAID). Crimean-Congo Hemorrhagic Fever virus (CCHFV) strain Ibr10200 was obtained from BEI resources (NR-37381) and propagated in VeroE6 cells. All work with infectious CCHFV was performed at biosafety level 4 (BSL-4) using appropriate standards for this containment level.

### Plasmid constructs

For host-virus interaction studies, RefSeq strains Rift Valley Virus RefSeq ZH-548 (S segment, NC_002549.1, M segment NC_014396.1, L segment NC_014397.1), La Crosse virus RefSeq LACV/human/1960 (S segment, NC_077808.1, M segment NC_077809.1, L segment NC_077810.1), Crimean-Congo hemorrhagic fever virus IbAr10200 (S segment, NC_005302.1, M segment NC_005300.2, L segment NC_005301.3), Sin Nombre Virus NM H10 (S segment, NC_005216.1, M segment NC_005215.1, L segment NC_005217.1), and Oropouche Virus BeAn19991 (S segment, NC_005777.1, M segment NC_005775.1, L segment KP052850.1) were selected. Viral protein genes were codon optimized for human cells, engineered with a C-terminal 2XStrep affinity tag, synthesized using Twist Bioscience gene fragment synthesis services, and cloned into a pTwist-EF1alpha-2xStrep-Puro mammalian expression vector following NEBuilder^®^ HiFi DNA Assembly standard protocol (E2621L, New England Biolabs). For M-segment proteins, virus-specific initial signal peptides were introduced when no internal signal peptide was found in *silico* analysis. N proteins were fused to a N-terminal 2XStrep tag.

Plasmids for the production of rOROV and rOROV-ZsG pTVTOROVS, pTVTOROVM, and pTVTOROVL, pT7OROV-M ZsG were a gift of Natasha Tilston-Lunel (Indiana University School of Medicine, Indianapolis, IN, USA) and have previously been described^98,99^. Plasmids for Strep-tag pull-down of AP-1 adaptor complex, σ1-mCherry^102^, pEGFPN1-Hs beta1^103^, and pcDNA3-HA-gamma-adaptin-1 were a gift from Stephen Royle (Addgene plasmid #186578), James Hurley (Addgene plasmid #45927) and William Sellers (Addgene plasmid #10712), respectively. hAP1M1-mCherry was constructed by replacing AP1S1 (σ1 subunit) with AP1M1 (µ1 subunit). Plasmids for pull-down of the CIA transport complex were generated by synthesizing codon-optimized MMS19-HA, CIAO2B-V5, and CIAO1-FLAG gene fragments and cloning them into the pcDNA3.1 backbone.

Human Bax 2-171 was codon-optimized for recombinant expression in E.coli (IDT, Coralville, IA, G-block) and cloned into a TEV-cleavable MBP-fusion plasmid 1C. pET His6 MBP Asn10 TEV LIC cloning vector (1C) was a gift from Scott Gradia (Addgene plasmid # 29654) All constructs were confirmed through whole-plasmid DNA sequencing before use.

### Antibodies

For CDK9 IP, a rabbit monoclonal anti-CDK9 antibody (Cell Signaling Technology, 2316S) was used according to the manufacturer’s instructions (1:100). Primary antibodies used for western blotting were rabbit anti-human MePCE (Bethyl Laboratories, A304-184A), rabbit anti-human LARP7 (Bethyl Laboratories, A303-723A), rabbit anti-human RNA polymerase II (Pol II; Bethyl Laboratories, A300-653A), rabbit anti-Cyclin T1 (Bethyl Laboratories, A303-499A), rabbit anti-CDK9 (Bethyl Laboratories, A303-493A), rabbit anti-LRP1 (Cell Signaling Technology, 64099), and mouse anti-β-actin (Santa Cruz Biotechnology, sc-47778). Fluorescent secondary antibodies used for western blotting were goat anti-rabbit 680 nm (Thermo Fisher Scientific, A-21076) and goat anti-mouse 680 nm (Thermo Fisher Scientific, A-21057). HRP-conjugated secondary antibodies were Peroxidase AffiniPure goat anti-mouse IgG (H+L) (Jackson ImmunoResearch Laboratories; Fisher Scientific, NC9491974) and Peroxidase AffiniPure goat anti-rabbit IgG (H+L) (Jackson ImmunoResearch Laboratories; Fisher Scientific, NC9611376). Primary antibodies were used at 1 μg/ml and secondary antibodies at 200 ng/ml.

### Synthetic peptides

Synthetic peptides labelled with Carboxyfluorescein were ordered for fluorescence polarization (FP) assays. Three peptides with N-terminal Carboxyflourescein (FAM) and aminohexanoic acid linker (Ahx) covering the RFVF NSm C-terminal region were ordered from Genscript (Piscataway, NJ). Cys79 was replaced by Ser to avoid problems of disulfide formation. Peptides sequences ordered are: NSm71-94: FAM-Ahx-KKRVGIVRSERRRDAKQIGRET, NSm90-108: FAM-Ahx-RETMAGIAMTVLPALAVFA, NSm71-115: FAM-Ahx-KKRVGIVRSERRRDAKQIGRETMAGIAMTVLPALAVFALAPVVFA. As positive control we used a synthetic peptide from human Bid BH3, 80-99, (5-FAM-EDIIRNIARHLAQVGDSMDR, Anaspec, Fremont, CA).

### Generation of recombinant OROV and propagation of OROV and LACV virus

To generate rOROV and rOROV-MZsG viruses, we seeded 3×10^5^ BSR-T7/5 cells/well in 6-well plates. The next day, cells were transfected with 1 µg of pTVTOROVS, pTVTOROVL, and pTVTOROVM/pTVTOROV-MZsG plasmids using JetPRIME^®^ transfection reagent (101000046; Polyplus). Four hours post transfection, the transfection reagent was removed and fresh media was added. Recombinant virus production was assessed daily for cytopathic effect of ZsGreen1 (ZsG) green fluorescence expression for 7 days. At seven days post-transfection, culture medium was collected and viral yield assessed through TCID50 on Vero monolayers. rOROV and LACV passage-0 virus stock (p0) were propagated using confluent T75 Huh-7.5 or SH-SY5Y cells with 150 µl of p0 viral stock. 48 h or 72 h post inoculation, virus was collected, spun down at 15000 rpm to remove debris, aliquoted and stored at −80 °C. Passage-1 virus stock was titered using standard TCID50 assay.

### Strep-tag Affinity Purification for Mass Spectrometry

9×10^6^ HEK293T cells were seeded in 15 cm dishes and incubated at 37°C and 5% CO2 overnight. The next day, cell culture media was replaced with 20 mL of fresh media 1 h prior transfection. Subsequently, cells were transfected with 15 µg of Bunyavirus expression constructs using JetPrime transfection reagent at a 2:1 reagent:DNA ratio following the manufacturer’s instructions. pTwist-EF1alpha-2xStrep-Puro and pTwist-EF1alpha-2xstrep-GFP-IRES-Puro were used as empty vector and GFP controls, respectively. Approximately 48 h hours post-transfection, cells were incubated for 10 min at room temperature (rt) with 1X PBS without calcium and magnesium (21-040-CM, Corning) supplemented with 10 mM EDTA pH 8 (z46034CI, Corning) to allow cells to detach from the plate. Cells were collected, resuspended and pelleted at 700 rpm for 5 min at RT in Protein LoBind® tubes (022431081, Eppendorf). PBS-EDTA was carefully removed and cells were washed twice with 1 mL of ice-cold PBS with a spinning at 1200 rpm for 5 min at rt between washed. Washed, pelleted samples were stored at −80 °C until cell lysis.

### Sample Preparation for Affinity Purification Mass Spectrometry (AP-MS) Studies

Frozen cell pellets were thawed on ice for 10–15 minutes and subsequently resuspended in 1 ml of immunoprecipitation (IP) buffer (50 mM Tris-HCl pH 7.4 at 4 °C, 150 mM NaCl, 1 mM EDTA) containing 0.5% Nonidet P40 substitute detergent (Fisher, cat#PI85125), cOmplete mini EDTA-free protease inhibitor tablets (Roche, cat#11836170001) and PhosSTOP phosphatase inhibitor tablets (Roche, cat# 4906845001). For cell lysis, samples were rotated at 4 °C for 30 minutes, frozen on dry ice for 20-25 minutes, partially thawed at 37 °C, and then allowed to thaw completely on ice. This freeze-thaw cycle was repeated once followed by centrifugation at 13,000 g for 15 minutes at 4 °C to separate the cellular debris and insoluble fractions. Clarified lysate samples were transferred into individual wells of a 96-well deep-well plate for high-throughput automated affinity purification using the KingFisher Flex magnetic particle handling system (Thermo Scientific, cat#5400610) at 4 °C. 40 µL of MagStrep Srep-Tactin XT magnetic beads were washed twice with 1mL wash buffer (IP buffer with 0.05% NP40) in deep-well plates. Washed beads were then incubated for 2 hours with 0.96 mL of cell lysate to allow binding of Strep-tagged proteins. Following incubation, beads were subjected to three sequential washes with 1 ml of wash buffer and one final wash withIP buffer to remove non-specifically bound proteins.

For on-bead digestion, beads were resuspended in 50 μL of denaturation-reduction solution (2 M urea, 50 mM Tris-HCl pH 8.0, 1 mM dithiothreitol) and incubated at 37 °C for 45 minutes. Cysteine residues were chemically modified through dark-phase alkylation with 3 mM iodoacetamide (I1149-5G, Sigma-Aldrich) for 1 h, followed by quenching of unreacted iodoacetamide with 3 mM dithiothreitol for 10 minutes. The bead-immobilized proteins were then digested overnight at 37 °C with 0.5 µg trypsin (Promega, cat#V5113), with additional 0.25 µg trypsin added and incubated for 2 hours. All incubation steps maintained constant orbital agitation at 1,000 rpm. Digested supernatants were pooled with an additional 50 μl of Tris-HCl buffer (50 mM, pH 8.0) used to rinse the beads, then acidified with trifluoroacetic acid (Sigma, 302031-100ML) to achieve a final concentration of 0.5% (pH < 2.0). Acidified peptide samples were desalted using BioPureSPE Mini-96-Well, PROTO 300 C18 reversed-phase solid-phase extraction cartridges (HNS S18V; The Nest Group) according to manufacturer specifications for mass spectrometry analysis.

### MS data acquisition and data analysis

Freeze-dried samples were resuspended in 25 ul of 0.1% formic acid before filtering through 0.45 µm filter and injection onto the Thermo Scientific Vanquish Neo HPLC platform on-line with a Thermo Exploris 480 Orbitrap Mass Spectrometer. Peptides were separated using a Bruker 15 cm long 150 µm ID PepSep column packed with 1.5 µm BEH particles, over a 64 min gradient with mobile phase A composed of 0.1% formic acid in water and mobile phase B composed of 0.1% formic acid in 80% acetonitrile, with all MS1 and MS2 spectra collected in the orbitrap in positive ion mode. The chromatographic gradient ran at a 600 nl/min flow rate throughout. The gradient started at 4% B before increasing to 30% B over 35 minutes, followed by an increase to 40% B over 3 minutes, and finishing with a wash of 90% B for 6 minutes. Full scans were collected between a mass range of 350 to 1250 m/z at a resolution of 120,000 with a normalized AGC target of 100% and the maximum injection time set to “Auto”. Data-dependent scans were collected at a resolution of 15,000 with a normalized AGC target of 200% and maximum injection time set to “Auto”. Precursors were selected for sequencing based on an allowed charge state of 2–6, and a dynamic exclusion after two sequencing events for 20 seconds of precursors within 10 ppm. The total cycle time of the full scan and all dependent (MS2) scans was 1 second. Data was acquired using the Thermo software Xcalibur (4.2.47), Tune (2.11 QF1 Build 3006), and instrument suitability was monitored by QCloud.

The proteomic data were searched using Fragpipe against the UniProt-reviewed human proteome, enhanced green fluorescent protein (EGFP), and viral protein sequences. After proteins were identified, we used SAINTexpress (v.3.6.3)^104^ and MiST^105^ to calculate protein-protein interaction scores. For SAINTexpress, the -L3 option was used, which means only the 3 largest spectral counts from controls were considered. To determine the high-confidence interactors (HC-PPIs), we used two filtering criteria: SAINTexpress Bayesian false-discovery rate (BFDR) ≤ 0.05 and MiST score ≥ 0.7. For all proteins meeting these thresholds, known stable protein complex annotations were retrieved from the CORUM database^106^. These interactions were then visualized using Cytoscape (v.3.10.4)^107^ with prey nodes colored on a gradient according to their interaction scores (K), calculated as the mean of the MiST and SAINT scores.

#### GO enrichment and Venn analysis

Enriched pathways and functional gene-sets for HC-PPIs were identified using the enricher function from the clusterProfiler R package^108^. GO terms for biological processes were obtained using the get_GO_data function in the same package. Terms with adjusted P < 0.05 were considered significant, and we further selected non-redundant terms from this list. To do this, we first built a GO term tree based on distance, calculated as (1 - Jaccard similarity coefficient of shared genes) between terms. This tree was cut at h = 0.99 to obtain clusters of non-redundant gene sets. When more than one significant term belonged to the same cluster, only the term with the lowest adjusted P value was kept.Venn analysis was performed using web-based tool InteractiVenn^109^. Gene duplicates per virus were removed for the analysis.

### AlphaFold3-Based Prediction of Viral–Host Protein–Protein Interactions

For each viral–host protein pair identified in the HC-PPI dataset, structural models were generated using AlphaFold3^54^. Predictions were performed using five different random seeds, with five samples generated per seed (25 models per pair in total). For each pair, we report the mean interface predicted TM-score (ipTM) and the maximum ipTM calculated across all models.

### Network propagation analysis

To identify host proteins functionally associated with each viral protein, a network propagation was independently performed for each viral protein using its AP-MS interactors as the seed nodes. Propagation was performed on the Reactome Functional Interactions (FI) network^110^ using a random walk with restart (RWR) algorithm. A restart probability of 0.2 was used to maintain a balance of local connectivity to the seed proteins and exploration of the broader interaction network. 20,000 simulations were performed for each propagation to control for node degree bias. During each simulation, the labels of the seed proteins were randomly shuffled across the network to generate a null distribution. An empirical p-value was then calculated by determining the proportion of random propagation runs that produced a score greater than or equal to the observed propagation score for each node for the random propagations.

Significant genes (p < 0.01) were retained for gene set overrepresentation analysis (GSOA). GSOA was performed using the enricher function from the clusterProfiler package^111^ (version 2.12.0) in R with default parameters. For each viral protein, the most significantly enriched Gene Ontology Biological Process (GOBP) term was selected (required adj.p < 0.05) and visualized as a heatmap to compare functional enrichment across all of the viral proteins. To further facilitate biological interpretation, the representative GO terms were manually grouped into broader functional categories based on their shared biological functions. These categories included: a) RNA processing and gene expression, b) protein homeostasis, c) mitochondrial and energy metabolism, d) cytoskeleton, e) DNA and chromosome organization, and f) immune and antigen presentation.

For each biological process umbrella category, subnetworks were extracted. Genes within GO terms identified as significantly enriched were retained. To preserve connectivity between propagated genes and their corresponding viral proteins, AP-MS interactors belonging to the same GO gene set were additionally included, even if they did not meet the network propagation significance threshold. Protein–protein interactions between the retained genes were obtained from the Reactome FI network and visualized in Cytoscape^107^. AP-MS interactors that did not have a direct Reactome FI connection to any significantly propagated gene were excluded from the final network visualization.

Category-specific additional filtering was applied to improve the interpretability of each network. Cytoskeleton and DNA and chromosome organization networks were excluded because they contained too few significantly enriched viral proteins and propagated genes for meaningful visualization. For the remaining subnetworks, empirical network propagation significance thresholds were applied in order to keep the strongest associations (RNA processing and gene expression, p < 0.0001; protein homeostasis, p < 0.0001; mitochondrial and energy metabolism, p < 0.01; immune and antigen presentation, p < 0.005). Additionally, for the RNA processing and gene expression and protein homeostasis subnetworks, propagated genes were only kept if they were connected to an AP-MS interactor via a single Reactome FI edge, thereby excluding genes located further downstream in the interaction network. For the RNA processing and gene expression subnetwork, edges were further restricted to interactions supported by annotated protein complexes in the CORUM database

### Microscopy

Fluorescence microscopy was used to determine the subcellular localization of the Bunyaviral proteins. Briefly, 8-well Nunc™ Lab-Tek™ II Chamber Slides (154453, Thermo Scientific) were coated with 100 µl fibronectin (F1141, Sigma-Aldrich) and left to dry for 45 min at rt. Dried chambers were washed 1X with PBS before seeding of 3×10^4^ HEK293T cells/well, and placed in the incubator for 24 h under standard incubation parameters. The next day, cells were transfected with 0.25 µg DNA of individual Strep-tag viral proteins, Empty Vector or GFP control with JetPrime transfection reagent following manufacturer’s protocol. 24 h post-transfection, cells were washed with 1X PBS, fixed for 15 min at rt with 4% paraformaldehyde (PFA), and washed 1X PBS for 5 min with gentle rocking. Next, cells were permeabilized with 0.5% TritonX-100 (A16046.AP, ThermoScientific) in PBS at rt for 5 min, PBS washed, and blocked with 3% BSA in PBS for 1 h at rt with constant shaking. After blocking, cells were washed, and stained for the following markers in 50 µl of 3% BSA/PBS for 1 h at rt in the dark: Endoplasmic reticulum (rabbit polyclonal GRP78-AF657, 1:200 dilution, PA1-014A-A647, Invitrogen), F-actin (Phalloidin-AF555, 1:400 dilution, A34055, Invitrogen) and viral proteins (Strep-Tactin®XT DY-488, 1:500 dilution, 2-1562-050, IBA Lifesciences). After staining, cells were washed twice with PBS for 10 min with gentle shaking, stained with Hoetsch (1:2000 dilution) in BPS for 10 min at rt to visualize cellular nuclei, and washed with PBS with agitation to remove any remaining staining solutions. Subsequently, stained chambers were mounted by removing the polystyrene media chamber attached to a standard glass slide, adding ProLong™ Gold Antifade mounting media onto the slide, carefully adding the coverslips, and sealing with clear nail polish overnight in the dark. Stained cells were imaged on an Olympus Fluoview FV3000 (fv3000, Olympus) confocal microscope with a 40-60X objective. Documentation was performed with FLUOVIEW (Olympus) and image processing with ImageJ2/Fiji package and/or Adobe Photoshop (Adobe Systems Inc).

### Strep Tag pull-down assay

3.9×106 HEK293T cells were seeded in 10 cm plates and incubated overnight under standard conditions. 30 minutes before transfection, the media was refreshed on all plates. 5 ug DNA of distinct viral proteins were transfected using jetPRIME® transfection reagent (201000003, Sartorius) following the manufacturer’s protocol. After 48 hours, culture media was removed from the plates and cells were washed once with PBS without calcium and magnesium (21-040-CM, Corning). 500 ul of 0.5% NP40 lysis buffer (50 mM Tris-HCl pH 7.5, 150 mM NaCl, 1 mM EDTA) supplemented with protease and phosphatase inhibitors (78447, Thermo Scientific) was added directly into each plate and incubated on ice for 5 minutes. Cell lysates were collected using a cell scraper (353089, Falcon), vortexed and centrifuged at 13,000 RPM for 15 minutes at 4 °C. 25 ul of MagStrep® Strep-Tactin®XT beads (2-5090-002, iba) per sample were prepared and washed with wash buffer (same as lysis buffer) using a magnetic rack and resuspended in 50 ul of lysis buffer. 50 ul of the clarified lysate was saved to serve as input sample and stored at −80 °C, while the remaining lysate was mixed with the prepared beads and incubated overnight at 4 °C while spinning in a rotator. Using a magnetic rack, 50 ul of the fluid was saved as flow through control and stored at −80 °C while the rest was discarded. The beads were washed 5 times using wash buffer, and then resuspended in lysis buffer with 4x Laemmli Sample Buffer (1610747, Bio-Rad Laboratories) containing 2-Mercaptoethanol (M7154, Sigma), and boiled for 5 minutes at 95 °C to release the protein. Using a magnetic rack the eluate was separated from the beads and stored at −80 °C for western blotting.

### Immunoblotting

For viral protein expression cells were lysed using RIPA buffer (NaCl, Triton X-100, SDC, SDS, Tris-HCl) plus protein inhibitors (78447, Thermo Scientific). Protein concentrations were determined by DC Protein Assay (5000112, Bio-Rad Laboratories) using an Infinite® 200 Pro plate reader (30050303, Tecan). Protein concentration was optimized for successful protein visualization and concentrations ranging from 5 to 40 ug were solubilized in 4x Laemmli Sample Buffer (1610747, Bio-Rad Laboratories) containing 2-Mercaptoethanol (M7154, Sigma), boiled for 5 minutes at 95 °C, cooled down and resolved by electrophoresis using Criterion TGX™ Precast 4-20% gradient gels (5671095, Bio-Rad Laboratories). Proteins were blotted to a PVDF membrane (1620177, Bio-Rad Laboratories) by Trans-Blot® Turbo™ Transfer System (1704150EDU, Bio-Rad Laboratories), and blocked for 1 hour at RT with 5% milk (31FZ84, RPI) in TBST (Tris-HCl, NaCL, Tween-20, H20). For protein detection, Strep-tag Antibody (1:700, mouse) (34850, Qiagen) was incubated overnight at 4 °C in 1% BSA (0332-1KG, VWR Chemicals) in TBST. After 3 washes with TBST, anti-Mouse IgG Heavy and Light Chain Cross-Adsorbed Antibody HRP Conjugated (1:5000, goat) (A90-516P, Bethyl) was incubated for 1 hour at RT. Blots were detected using SuperSignal™ West Femto Maximum Sensitivity Substrate (34096, Thermo Scientific) and documented with ChemiDoc™ MP Imaging System 12003154, Bio-Rad Laboratories).

Expression of MHC HLA downregulation was analyzed by protein immunoblot as described above. 20 ug of each protein was loaded. For protein detection, MHC Class I EMR8-5 Antibody (1:1000, mouse) (88274, Cell Signaling Technology), Strep-tag Antibody (1:700, mouse) (34850, Qiagen), GAPDH Antibody G-9 (1:1000, mouse) (sc-365062, Santa Cruz Biotechnology), and anti-Mouse IgG Heavy and Light Chain Cross-Adsorbed Antibody HRP Conjugated (1:5000, goat) (A90-516P, Bethyl) were used. Membranes had to be stripped in between incubations due to overlapping expected molecular weights. Restore™ Western Blot Stripping Buffer (21063, Thermo Scientific) was used as per the manufacturer’s instructions. The membranes were then washed 3 times, re-blocked for 30 minutes, and incubated with the antibody of interest.

For detection of MHC heavy chain (HC), 10 ul of solubilized samples were loaded. Anti Human HLA Class I Heavy Chain (Restricted expression) antibody (1:1000, mouse) (MUB2037P, Nordic-MUbio), beta2-microglobulin D8P1H antibody (1:1000, rabbit) (12851, Cell Signaling Technologies), Strep-tag Antibody (1:700, mouse) (34850, Qiagen), and GAPDH Antibody G-9 (1:1000, mouse) (sc-365062, Santa Cruz Biotechnology) were used. Anti-Rabbit IgG Heavy and Light Chain Cross-Adsorbed Antibody HRP Conjugated (1:5000, goat) (A120-201P, Bethyl) and anti-Mouse IgG Heavy and Light Chain Cross-Adsorbed Antibody HRP Conjugated (1:5000, goat) (A90-516P, Bethyl) were used to detect proteins. Stripping of the membranes was required in between visualizations.

Immunoblots for the siRNA knockdown experiment were prepared by collecting cell lysates 18-hours post-transfection in RIPA buffer supplemented with protein inhibitors (as described above) and clarifying by centrifugation at 25,000 rcf for 15 minutes at 4 °C. Protein concentration was quantified using the Pierce BCA Protein Assay Kit (Thermo Fisher Scientific, 23225). 15–30 μg of protein was loaded per sample into a 15-well 12% polyacrylamide gel cast using the Bio-rad Mini-PROTEAN Tetra Cell Casting Module (1658022). After denaturing electrophoresis, proteins were transferred to a 0.45 μm nitrocellulose membrane (Bio-rad, 1620094) using the Bio-rad Trans-Blot® Turbo Transfer System (1704150) with Bio-rad transfer reagents (12023835, 10026938), following the manufacturer’s transfer protocol and the mixed-molecular weight transfer preset protocol. Membranes were blocked at room temperature in 10% FCS in PBS for 1 hour. Primary antibodies were diluted 1:1000 in 5% FCS in PBS (Rabbit anti-Cyclin T1 Antibody, Bethyl, A303-499A; Rabbit anti-CDK9 Antibody Affinity Purified, Bethyl, A303-493A; Rabbit anti-LRP1 ab, Cell Signaling Technology, 64099; beta Actin Antibody (C4) (sc-47778, Santa Cruz Biotechnology) and incubated overnight at 4 °C. HRP-conjugated secondary antibodies (Jackson Immuno Research Labs Peroxidase AffiniPure Goat Anti-Mouse IgG (H+L) 2.0 ml Fisher Scientific, NC9491974; Jackson Immuno Research Labs Peroxidase AffiniPure Goat Anti-Rabbit IgG (H+L) 2.0 ml, Fisher Scientific, NC9611376) against the primary antibody species were incubated for 1-hour at room temperature. Blots were imaged on the Bio-Rad Chemidoc MP Imaging System using the chemiluminescence Pierce Substrate for Western Blotting (VWR, PI80196).

### siRNA Knockdown

Silencer™ siRNAs targeting CDK9 (s2834), Cyclin T1 (CCNT1) (s2541), LRP1 (s8279), or non-targeting negative control 1 (4390843) were purchased at Thermo Fisher Scientific. Lyophilized siRNAs were reconstituted in nuclease-free water, aliquoted, then thawed and diluted in OPTI-MEM to 1 µM (1 pmol/µL) working stocks prior to transfection. Cells were reverse-transfected with Lipofectamine RNAiMAX (Thermo Fisher, 13778030), scaled and optimized for the cell type to minimize toxicity, following the manufacturer’s guidelines. Transfection was performed at 1.5 pmol/well in a 96-well plate for IncuCyte imaging or 18.75 pmol/well in a 12-well plate for RT-qPCR and immunoblot knockdown validation, scaled according to the manufacturer’s guidelines. Cells were either infected eighteen hours post-transfection or harvested for RNA or protein.

### RNA extraction and RT-quantification

Cells transfected with siRNA for knockdown validation were lysed for RNA analysis 18 hours post-transfection using TRIzol Reagent (Thermo Fisher Scientific, 15596026). RNA for gene expression analysis was purified using Zymo Research Direct-zol RNA Miniprep Plus kit (Zymo Research, R2050) according to the manufacturer’s instructions. RNA concentrations were quantified using a NanoDrop UV-Vis Spectrophotometer (ND-1000). cDNA was synthesized using iScript Reverse Transcription Supermix (Bio-Rad, 1708841) by adding 200–400 ng total RNA to the reaction mixture containing random primers, following the manufacturer’s guidelines. Real-time PCR was performed using Maxima SYBR Green qPCR Master Mix (ThermoFisher Scientific, FERK0253). Primers were purchased from ELIM BIOPHARM; primer sequences are listed in Table 1. Host gene expression was normalized to hRPL13a and calculated fold change as ddCt relative to the non-target control siRNA transfection condition.

**Table 1.**
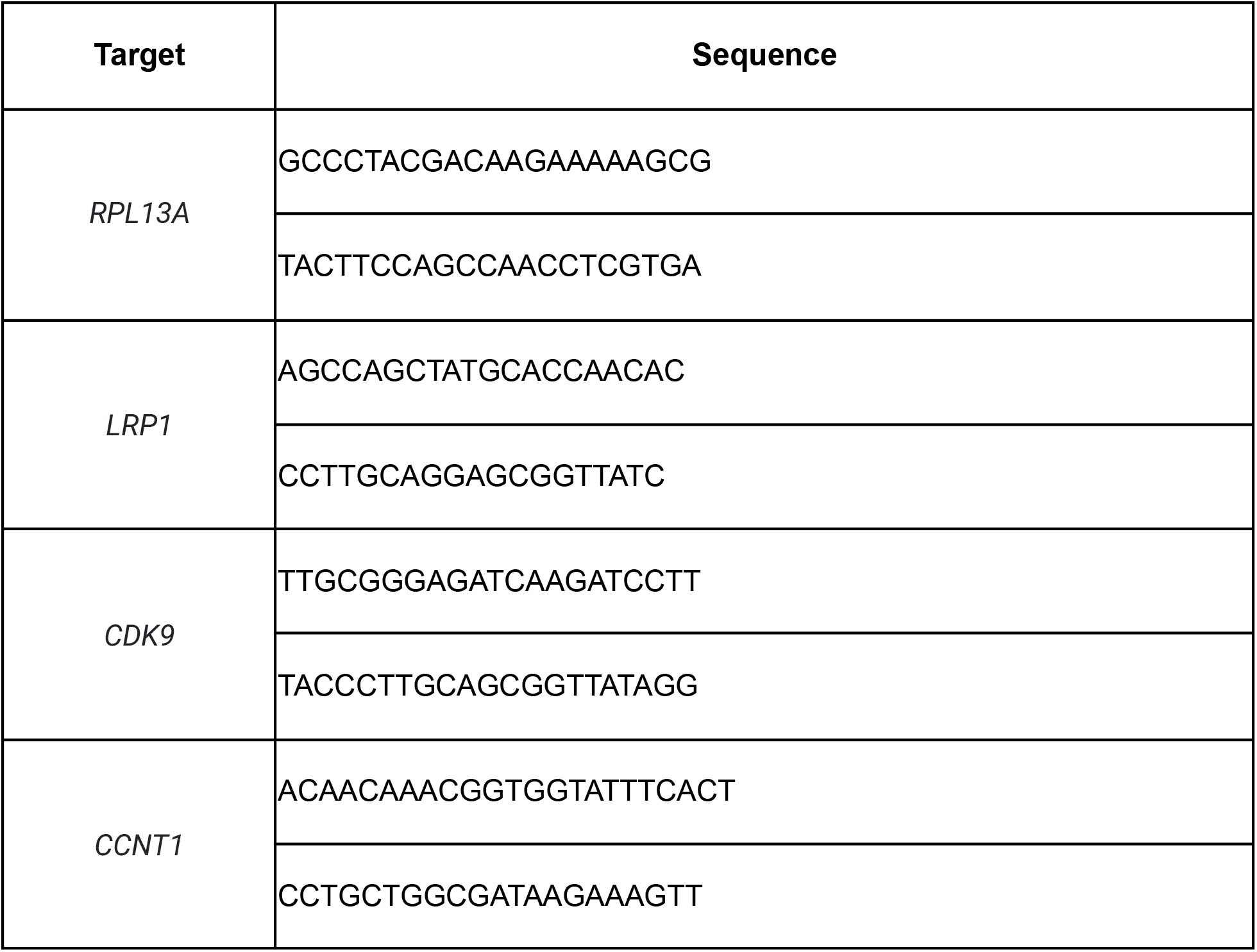
Primer sequences for real-time PCR analyses.

### IncuCyte Assay

Huh-7.5 and SH-SY5Y cells were reverse-transfected (described above) with siRNA in a 96-well Nunc Edge plate (Nunc Edge 96-Well Plate, 167425, Thermo Fisher Scientific), with three biological replicate wells per condition. At 18 hours post-transfection, cells were infected with a ZsGreen-reporter Oropouche virus (rOROV-MZsG) grown in Vero E6 cells and harvested after 72 hours (described above) at an MOI of 1 for SH-SY5Y or 0.4 for HUH-7.5. The infection inoculum was in standard cell culture medium for HUH7.5 and SH-SY5Y (described above), and the medium was not removed post-infection. Plates were imaged every 2 hours for 72 hours on an IncuCyte S3/SX1 (Sartorius) equipped with an S3/SX1 G/R optical module, using a 10× objective and acquiring Phase and Green channels. Viral replication was quantified using an automated IncuCyte analysis pipeline as Green Integrated Intensity Object Average normalized to Phase Area per image; each well’s signal was further normalized to the mean of the uninfected control wells at the initial timepoint.

### Expression and purification of human Bax

hBax 2-171 was codon-optimized for recombinant expression in E.coli (IDT, Coralville, IA, G-block) and cloned into a TEV-cleavable MBP-fusion plasmid 1C (addgene #29654, Kanr) using ligation independent cloning. Recombinant plasmid 1C-Bax2-171 was transfected into BL21*(DE3) and expanded in Terrific Broth, followed by induction with 0.3 mM IPTG at 18 °C for 16 hrs. Cells were centrifugated at 5000 x g and frozen in liquid nitrogen.

We purified the MBP-Bax fusion protein, as well as the cleaved Bax and MBP protein separately. Pellets from 2 l E. coli culture were resuspended in lysis buffer (25 mM Tris/HCl pH 8.0, 0.3 M NaCl, 1 mM DTT) with 0.1 mg/ml lysozyme, stirred for 30 min, and lysed by sonication after addition of protease inhibitors AEBSF and cOmplete EDTA-free Protease Inhibitor Cocktail (Roche, Indianapolis, IN). The lysate was cleared by centrifugation and the supernatant applied to a 5 ml His-Trap FF column (Cytiva, Marlborough, MA), equilibrated in buffer A1 (20 mM Na-HEPES pH 7.4, 0.3 M NaCl, 10% glycerol, 1 mM DTT). The column was washed with 20 column volumes (CV) of buffer A1 and eluted with a linear gradient of buffer B1 (20 mM Na-HEPES pH 7.4, 0.3 M NaCl, 10% glycerol, 500 mM imidazole) over 20 CV. Fractions containing MBP-Bax fusion protein were combined, diluted 1:6 with buffer A2 (20 mM Tris/HCl pH 8.0, 10% glycerol, 1 mM DTT) and loaded on a 5 ml HiTrapQ anion exchange column (Cytiva, Marlborough, MA), followed by gradient elution with buffer B2 (20 mM Tris/HCl pH 8.0, 1 M NaCl, 10% glycerol, 1 mM DTT). The central peak fractions with MBP-Bax fusion from the HiTrapQ elution were combined and flash frozen in liquid nitrogen or used for TEV-digest to purify the individual Bax.

The 6xHis-MBP-Tev-target fusion protein was digested with TEV protease (25:1 (w/w)) at 4 °C overnight and re-applied to a 5 ml His-Trap FF column. Cleaved Bax protein eluted in the flow-through of the column with TEV protease and MBP-protein being retained on the His-Trap column and eluted in the gradient. Fractions were analyzed on SDS polyacrylamide gels, pooled, and frozen in liquid nitrogen for future experiments.

### Fluorescence polarization

All dilutions of protein and FAM-labelled peptides were made in FP-buffer (10 mM HEPES pH 7.3, 150 mM NaCl, 2 mM EDTA, 0.5% OG, 0.5 mM TCEP). MBP-Bax, Bax, or MBP protein dilutions were combined with FAM-labelled peptide in a final assay volume of 60 μl and at a final FAM-peptide concentration of 4 nM. Three times 10 ul of each solution were transferred to a Greiner 384 Flat Bottom Black Small volume plate (#784076, Greiner, Monroe, NC).

Fluorescence anisotropy was measured at 20 °C with a Envision 2105 plate reader (Revvity, Waltham, MA) with an excitation wavelength of 480 nm, and an emission wavelength of 535 nm. All measurements for one experiment were done in triplicate, and each experiment was repeated 3 times and analyzed with GraphPad Prism Version 11. Binding curves were fit with a single site quadratic binding equation^112,113^: Y=Bmax*(((x+L+Kd)-sqrt((x+L+Kd)^2 - (4*x*L)))/(2*L)) where Bmax is the maximum specific binding, L is the concentration of nucleic acid, x is the concentration of MBP-Bax or Bax/MBP, Kd is the apparent dissociation constant for Binding protein and FAM-labelled peptide. Error bars are representative of the standard deviation from the mean of three experimental replicates.

### Alphafold prediction of RVFV-Bax/HLA-NSm’ complexes

Structural predictions for the complex of RVFV NSm (aa71–115) and human Bax (aa1–166) (Uniprot Q07812) were generated with AF3 via the web server (https://alphafoldserver.com). Two stoichiometries were modeled (1:1, 2:2). For the 1:1 complex, the predicted template modeling (pTM) and interface pTM (ipTM) scores were 0.52 and 0.20, respectively, indicating low confidence in the predicted interface. The 2:2 complex yielded improved scores (pTM = 0.64, ipTM = 0.60, an ipTM in the 0.6–0.8 intermediate-confidence regime). For subsequent molecular dynamics simulations, the Bax-RVFV Nsm constructs were as previously stated, using a series of variable length constructs for RVFV NSm (aa14–115, aa71–115, aa92–115); with exception of aa14–115 (1:2), RVFV NSm was modeled as a heterotetramer (2:2). Full length Bax (aa1–192) was used for the Bax homodimer; a truncated variant (aa12–166) was with RVFV NSm aa92–115. The initial HLA-NSm’ complex was generated in AF3 using the canonical sequence of HLA, and the following sequence for NSm’ (MIEGAWDSLREEEMPEELSCSISGIREVKTSSQELYRALKAIIAADGLNNITCHGKDPEDKISLIKGPPHKKRVGIVRCERRRDAKQIGRETMAGIAMTVLPALAVFALAPVVFA).

### Integrative modeling of the SNV-host protein complexes

Structural models of the SNV N protein bound to the human CIA targeting complex (CTC) and SNV NSs protein bound to the human adaptor protein 1 (AP-1) complex were computed using an integrative modeling approach^114–117^. Modelling proceeded through the standard four stages: gathering input information, representing the subunits and translating information into spatial restraints, configurational sampling and analysis and validation.

(1) Gathering input information: The SNV N-CTC assembly included CIAO2B, CIAO1, and MMS19. The integrative model was computed based on the structure of the *Drosophila* CTC complex (PDB 6TC0)^62^, the starting structures were obtained from pairwise AF3 predictions of the individual proteins of CTC, together with pairwise AF3 predictions used to define the SNV N-CTC interaction interfaces. In particular, the predicted SNV N-CIAO1 and SNV N-CIAO2B were used to position SNV N relative to the CTC. The SNV NSs AP-1 complex assembly included components APβ1, APγ1, APμ1, and AP1σ1. The integrative model was computed based on the *Mus Musculus* AP-1 complex X-ray structure (PDB: 1W63 template)^118^, the starting structures were obtained from pairwise AF3 predictions of the individual proteins of AP-1 complex, and pairwise AlphaFold predictions for SNV NSs versus all other members of the AP-1 complex. Fifteen AF3 models were generated for each pair and evaluated using iPTM and predicted aligned error (PAE) to quantify interface confidence and derive spatial restraints. Additionally, AF3 modeling suggested an oligomeric state for SNV NSs characterized by a coiled-coil trimerization interface.

(2) Representing subunits and translating data into spatial restraints: The CTC subunits and SNV N were represented as rigid bodies. For the AP-1 adaptor complex, components APβ1, APγ1, and AP1σ1 were represented as rigid bodies, whereas APμ1 and SNV NSs were represented as a combination of rigid and flexible beads to account for flexibility at the binding interface. Alternative models were ranked by a scoring function consisting of a sum of terms, each restraining one aspect of the model using a subset of input information. The spatial restraints included a binary binding mode (BBM) restraint on the relative positions and orientations of protein pairs derived from AF3 prediction sets, connectivity restraints between consecutive pairs of beads within a subunit, and excluded-volume restraints between non-bonded pairs of beads. The BBM restraint is designed for cases in which the binary binding modes are uncertain, as it accommodates multiple alternative binding configurations, represented as Gaussian mixture models.

(3) Configurational sampling to produce an ensemble of structures that satisfies the restraints: The initial positions and orientations of rigid bodies and flexible beads were randomized. Structural models were generated by replica exchange Gibbs sampling, based on the Metropolis Monte Carlo algorithm. Each Monte Carlo step consisted of a series of random translations of flexible beads and random translations and rotations of rigid bodies.

(4) Analyzing and validating the models: Model validation included selection of the models for validation; estimation of sampling precision; estimation of model precision; and quantification of the degree to which a model satisfies the information used to compute it^119^. The above four-step modeling protocol was scripted using the Python Modeling Interface (PMI) package, a library for modeling macromolecular complexes based on the open-source Integrative Modeling Platform (IMP) package v2.24 (https://integrativemodeling.org).

### Molecular dynamics simulations and analysis

The starting coordinates for the human HLA-β2m complex were taken from the experimental structure (PDB ID: 1I1Y)^120^. Coordinates for the other systems were obtained with AF3, as described above. Residue protonation states for each complex were assigned with PDB2PQR and PROPKA at pH 7.0. Complexes were prepared for molecular dynamics (MD) using *tleap* from Amber24 with the *Amber19_SB* force_field. Systems were solvated with TIP3P water in a truncated octahedral box with a minimum solute-to-edge distance of 10 Å, and neutralized with Na^+^/Cl^−^ ions. To reflect experimental conditions, an additional 0.15 M NaCl was added in excess of charge neutralization.

Simulations were performed stepwise: Systems were first energy-minimized for 2,500 steps using steepest-descent, followed by 2,500 steps of conjugate gradient, with positional constraint (100 kcal/mol/Å^2^) on all non-solvent atoms. Restrains were then released, and the system was further minimized for 10,000 steps of steepest-descent and conjugate gradient methods. The systems were heated to 300.0 K over 100 ps with a Langevin thermostat in the NVT ensemble with constraints (50 kcal/mol/Å^2^) applied on non-solvent atoms. Pressure was maintained at 1 atm with an MC barostat, with a collision frequency of 5 ps^−1^. Positional restraints were then iteratively released and densities allowed to equilibrate over 500 ps in the NPT ensemble at 300.0 K, and 1 atm. All calculations were carried out using an integration step of 2 fs. The SHAKE algorithm was applied to all hydrogen-containing bonds. MD simulations were conducted using the *pmemd* engine, with CUDA acceleration (Salomon-Ferrer et al., 2013). Unrestrained production simulations in the NPT ensemble were run for an initial 100 ns, after which each system was re-initialized in triplicate for 200 ns to provide a total of 1.8 μs.

Analysis of the trajectories was performed with *cpptraj* in AmberTools24^121^. Root-mean-square fluctuations (RMSF) were calculated per run over protein backbone atoms (C, CA, N, O) to assess system equilibration and dynamics. A representative cluster for each system was obtained by pooling the triplicate runs and applying hierarchical agglomerative approach clustering with a cutoff of 5.0 Å. Hydrogen bonds between two proteins in each complex were identified using a a distance cutoff of 3.0 Å and an angle cutoff of 135°. For the Bax-NSm systems, the contacts of each NSm/Bax sub-complex were combined into a single 1:1 complex for evaluation.

### Computational Approaches for Identifying Putative Target-Hit Pairs

ChemBL 35 was used for analysis. Host protein - Virus protein interactions (PPI) were first identified and collected through protein UniProt ID. We then identified the corresponding ChemBL ID. We first looked at approved or under clinical study drugs, ending up with 48 unique virus-human pairs with 36 unique compounds. For the human protein targets that do not have any approved or under clinical study drugs, we collected up to 5 most potent compounds (prioritized with ZINC22 availability). This allowed us to collect 172 compounds, with 97 compounds that could be found in the ZINC22 database. ZINC22 is a free multi-billion-scale (nowadays, might even be trillion scale) database of tangible compounds for ligand discovery. The detailed scripts for automatically gathering compound information from Uniprot ID could be found in the Supplementary Information.

### Co-immunoprecipitation (Co-IP) assay

Approximately 4×10^7^ HEK 293T cells (from American Type Culture Collection) in two 150 mm dishes were transfected with plasmids expressing Step-tagged NP using the JetPrime reagent (Sartorius Cat. 101000001). The following operations were all carried out at 4 °C or on ice unless stated otherwise. Two days after transfection, the cells were harvested and swollen in 10 mL hypotonic buffer A [10 mM HEPES-KOH (pH 7.9), 1.5 mM MgCl_2_ and 10 mM KCl] for 5 min and then centrifuged at 362 g for 5 min. The cells were then resuspended in 5 mL buffer A and disrupted by grinding 20 times with a Dounce tissue homogenizer (Fisher K885300-0007), followed by centrifugation at 3,220 g for 10 min to collect the nuclei in a 15 mL Falcon tube. The nuclei were then extracted with an approximately equal volume of hypertonic buffer C [20 mM HEPES-KOH (pH 7.9), 0.3 M NaCl, 25% glycerol, 0.2 mM EDTA, 1.5 mM MgCl_2_, 0.4% NP-40, 1 mM dithiothreitol and 1 × protease inhibitor cocktail (Sigma P8340)] for 30 min and then centrifuged at 20,800 g for 10 min to obtain the supernatant (nuclear extracts or NE). For cytosolic IP, the cells were subjected to fractionation using the Subcellular Protein Fractionation Kit (Thermo 78840) according to the manufacturer’s protocols. For CDK9 IP, the NE was mixed with 2 μg CDK9 antibody (2316S, CST) or normal IgG for control (Bethyl P120-101) and 15 μL Protein A agarose (Invitrogen 15918–014). All IP reactions were rotated at 4°C overnight. After being washed three times with 1 mL buffer D [20 mM HEPES-KOH (pH 7.9), 0.15 M KCl, 15% glycerol, 0.2 mM EDTA and 0.4% NP-40], the agarose beads were eluted with 30 μL 0.1 M glycine-HCl (pH 2.0) at room temperature for 15 min. For Western blot, 2% of the NE input and 50% of the IP eluate from each group were loaded into each NE and IP lane, respectively.

### Flow cytometry

To quantify surface and intracellular protein expression levels, immunofluorescence staining with conjugated antibodies (abs) followed by flow cytometric analysis with a Cytek® Aurora spectra analyzer was performed. In brief, 6×10^5^ HEK293T cells per well were seeded in 6-well plates and incubated overnight under standard conditions. The next day, 2 µg of plasmid DNA expression individual viral proteins or controls were transfected with JetPrime reagent. 48 h post transfection, cells were collected, pelleted by centrifugation at 200 rpm for 5 minutes, and resuspended in 500 µl of live/dead staining solution (1:1000 dilution of eBioscience™ Fixable Viability Dye eFluor™ 780 in 1X PBS) (65-0865-14, Invitrogen) for 30 min on ice in the dark. Cells were spun down 5 min at 2000 rpm and pellet washed with FACS buffer (2% FBS in PBS). Next, surface FcR receptors were blocked with 500 µl FACS buffer supplemented with 3 µl Human BD Fc Block per sample (564220, BD Biosciences) for 10 min at rt protected from light. Subsequently, cells were pelleted, and stained with saturating concentrations mouse Phycoerithrin (PE) monoclonal α-human major histocompatibility complex (MHC) class I, HLA-A,B,C (clone W6/32, 1:32 dilution, 311406, BioLegend) in FACS buffer for 30 min on ice in the dark. Subsequently, staining solution was removed, cells pelleted and washed twice with 1 mL PBS. Cells were divided into surface staining and intracellular staining. Cells stained only for surface expression were fixed in 100 µl of 4% PFA for 20 min at rt in the dark and resuspended in FACS buffer until further analysis. Meanwhile, for intracellular staining samples, cells were resuspended for at least 20 minutes at 4 °C in 250 µL of Cytofix/Cytoperm™ Fixation/ Permeabilization solution (554714, BD Biosciences), kept from dark. Permeabilized cells were washed twice in 1 mL 1X BD Perm/Wash buffer, and stained for 45 min in the dark with abs against intracellular MHC-I (PE, 311406, BioLegend) and/or Strep-tag viral proteins with FITC THE™ NWSHPQFEK Tag Ab (1:100 dilution, mouse monoclonal Ab, A01736, GenScript). Stained cells were washed twice with 1X BD Perm/Wash buffer and resuspended in FACS buffer for flow cytometry analysis with a Cytek® Aurora. For assessment of HLA allotype downregulation, cells were individually surface-stained as previously described using PE-conjugated anti-HLA-A,B,C, APC-conjugated anti-HLA-A2 (clone BB7.2; BioLegend, 343307), APC-conjugated anti-HLA-B7 (clone BB7.1; BioLegend, 372405), PE-conjugated anti-HLA-C (clone DT-9; BD Biosciences, 566372), APC-conjugated anti-CD46 (clone TRA-2-10; BioLegend, 352405), and their respective isotype controls (BioLegend, 400214, 400121, and 400321; BD Biosciences, 555058).

For analysis of total expression levels of individual viral proteins in HEK293T cells, cells were transfected as described and only intracellularly stained with FITC THE™ NWSHPQFEK Tag Ab (1:100 dilution). 10,000 events were analyzed using a BD LSRFortessa™ X-20 Cell Analyzer.

Data was analyzed with FlowJo v10.10.2.

### T cell activation

The RVFV NSm, NSm’ and Vector stable A375 cell lines were established by sorting BFP-positive cells using a BD FACSAria™ Fusion cell sorter. The β2M-knockout polyclonal A375 cell line was generated by lentiviral transduction with Cas9 and β2M sgRNA(CGCGAGCACAGCTAAGGCCA), followed by puromycin and blasticidin selection, and was used as a positive control. Generated A375-cell lines were then co-cultured with an NF-κB reporter Jurkat cell line expressing an NY-ESO-1-specific T-cell receptor (TCR) at a 1:1 effector-to-target cell ratio. After 24 h of co-culture, secreted NanoLuc luciferase activity was measured as a readout of Jurkat reporter cell activation.

### TCID50

TCID50 assays were conducted using Vero cells seeded at 1.2×10⁴ cells per well in 96-well culture plates and grown for 2 days. Then a 7-point 10-fold serial dilution was prepared and added on the cells in 6 replicates per sample. Seven days post-infection, cytopathic effect or ZsGreen1 expression were documented using the Incucyte^Ⓡ^ S3 system, prior fixing of plates with 10% formalin for 1 h. Subsequently, formalin was removed and fixed cells stained with Crystal Violet for 10 min. Stained plates were washed twice with water and allowed to dry. Viral titers calculated as 50% tissue culture infectious dose units as previously described ^122^.

### Bunyavirus infection

#### MP12-GFP antiviral testing

Cell lines (VeroE6 or A549) were seeded 24 hours before infection. At the time of infection, cells were pretreated for 1 hour with inhibitors diluted into maintenance media (DMEM for VeroE6 and DMEM:F12 for A549) supplemented with 2% FBS while keeping the addition of DMSO [MOU1] consistent throughout dilutions. Then, virus was added to the cells at an MOI of 0.1. Two hours later the virus was removed, cells were washed with PBS, and an inhibitor was added again for 18 hours. Cells were then fixed in paraformaldehyde (PFA) [MOU2] and GFP signal was measured by flow cytometry on the BD Biosciences LSR Fortessa at the WUSM Flow Cytometry Core.

#### LACV and OROV antiviral testing

The initial infection protocol was followed as for RVFV MP12-GFP. 18 hours post infection (hpi), the infected supernatant was taken from A549 cells and serially diluted inDMEM containing 2% FBS and then added to VeroE6 cells for one hour. Then, an equal amount of 2% methylcellulose in minimum essential media (MEM) was added to cells. Three days later, cells were fixed with PFA and stained with 0.5% w/v crystal violet (Fisher C506125) dissolved in 20% ethanol. Plaques were counted using CTL Immunospot.

#### ANDV antiviral testing

Confluent VeroE6 cells in 24-well plates were pre-incubated with serial dilutions from 50 to 0.05 uM of each compound for 2 h, and then incubated with an Andes Hantavirus CHI-7913 human isolate at MOI of 0.1. 48 h after infection, cells were lysated with a lysis buffer (LYS2, COBAS) and the viral nucleic acids were extracted using the Viral Nucleic Acid Extraction kit II (cat VR100, Geneaid). ANDV RNA molecules were determined by a RT-qPCR as previously described^123^, and normalized to the DMSO vehicle control set.

#### CCHFV antiviral testing

Huh-7.5 cells were seeded at a density of 4,000 cells per well of 384-well plates in DMEM supplemented with 2% FBS and 1% penicillin-streptomycin 24 hours before infection. Two-fold serial dilutions of the designated compound were added at a final starting concentration of 5 µM in 0.1% (v/v) DMSO using a I.DOT liquid handler (Cell Link, LLC, Woburn, MA, US). CCHFV was added at an MOI of 0.1 two hours after compound addition. Following a 24-hour incubation, cells were fixed in 10% neutral buffered formalin for six hours then removed from BSL-4 containment, per standard protocol. Cells were permeabilized using 0.1% TritonX-100 for 10 min at RT, washed with PBS, and stained using anti-CCHF N antibody (Cat# 04-0011, IBT Bioservices) diluted 1:1,000 in 2% bovine serum albumin (BSA) overnight at 37 °C. Plates were stained using Alexa488 Goat anti Rabbit secondary antibody (Cat# A-11008, ThermoFisher) at 1:1,000 in 2% BSA for one hour at 37°C. Nuclei were stained using Hoechst 33342 (1:10,000 dilution, Cat# 62249, ThermoFisher) for 10 min at rt, then imaged using a Cytation 1 plate reader (BioTek). Concentration responses were repeated in three independent experiments with technical triplicates.

### Drug Cytotoxicity

Cell lines (VeroE6 or A549) were seeded in white 96-well plates 24 hours before infection. Cytotoxicity for RVFV MP12, OROV, and LACV was determined during infection to assess if compounds contributed to a reduction in cell death. Cells were treated as above. Promega CellTiter-Glo One Solution reagent (Promega G8461) was added to cells 18 hpi. Cells were lysed by shaking for 2 minutes, followed by a 10-minute delay. Luminescence signal was measured with the Biotek Cytation 5 Imaging reader. Signal was normalized as a percentage of the cells treated with DMSO only. For ANDV infected cells, VeroE6 were treated by 48h with each compound and a CellTiter 96 AQueous One Solution Cell Proliferation Assay (Promega G3582) was added, incubated by 2h, and the absorbance was measured at 490nm in a Biochrom EZ Read 400 microplate reader (Biochrom, Holliston, MA, USA).

### Statistical analysis

Unless otherwise indicated, statistical analyses were performed using GraphPad Prism (version 11.0.0), with the specific statistical tests and conditions described in the corresponding figure legends.

## Notes

### Competing Interest Statement

The authors have declared no competing interest.

### Summary of Updates

Correction to author list to include missing author, correct author list order, and adding ORCID links

## References

1. Boshra, H. An overview of the infectious cycle of bunyaviruses. Viruses 14, 2139 (2022).

2. Naveca, F. G. et al. Human outbreaks of a novel reassortant Oropouche virus in the Brazilian Amazon region. Nat. Med. 30, 3509–3521 (2024).

3. Scachetti, G. C. et al. Re-emergence of Oropouche virus between 2023 and 2024 in Brazil: an observational epidemiological study. Lancet Infect. Dis. 25, 166–175 (2025).

4. Gräf, T. et al. Expansion of Oropouche virus in non-endemic Brazilian regions: analysis of genomic characterisation and ecological drivers. Lancet Infect. Dis. 25, 379–389 (2025).

5. Andes Virus Outbreak Working Group. Andes Hantavirus outbreak on a cruise ship, 2026. N. Engl. J. Med. 394, 2477–2479 (2026).

6. Hartman, A. L. & Myler, P. J. Bunyavirales: Scientific gaps and prototype pathogens for a large and diverse group of zoonotic viruses. J. Infect. Dis. 228, S376–S389 (2023).

7. Olschewski, S., Cusack, S. & Rosenthal, M. The cap-snatching mechanism of bunyaviruses. Trends Microbiol. 28, 293–303 (2020).

8. Guardado-Calvo, P. & Rey, F. A. The envelope proteins of the bunyavirales. Adv. Virus Res. 98, 83–118 (2017).

9. Malet, H., Williams, H. M., Cusack, S. & Rosenthal, M. The mechanism of genome replication and transcription in bunyaviruses. PLoS Pathog. 19, e1011060 (2023).

10. Ter Horst, S., Conceição-Neto, N., Neyts, J. & Rocha-Pereira, J. Structural and functional similarities in bunyaviruses: Perspectives for pan-bunya antivirals. Rev. Med. Virol. 29, e2039 (2019).

11. Lerolle, S., Freitas, N., Cosset, F.-L. & Legros, V. Host cell restriction factors of bunyaviruses and viral countermeasures. Viruses 13, 784 (2021).

12. Barker, J., daSilva, L. L. P. & Crump, C. M. Mechanisms of bunyavirus morphogenesis and egress. J. Gen. Virol. 104, (2023).

13. Verbruggen, P. et al. Interferon antagonist NSs of La Crosse virus triggers a DNA damage response-like degradation of transcribing RNA polymerase II. J. Biol. Chem. 286, 3681–3692 (2011).

14. Schoen, A., Lau, S., Verbruggen, P. & Weber, F. Elongin C contributes to RNA polymerase II degradation by the interferon antagonist NSs of La Crosse Orthobunyavirus. J. Virol. 94, e02134–19 (2020).

15. Kainulainen, M. et al. Virulence factor NSs of rift valley fever virus recruits the F-box protein FBXO3 to degrade subunit p62 of general transcription factor TFIIH. J. Virol. 88, 3464–3473 (2014).

16. Habjan, M. et al. NSs protein of rift valley fever virus induces the specific degradation of the double-stranded RNA-dependent protein kinase. J. Virol. 83, 4365–4375 (2009).

17. Barbosa, N. S. et al. ESCRT machinery components are required for Orthobunyavirus particle production in Golgi compartments. PLoS Pathog. 14, e1007047 (2018).

18. Ying, Q. et al. A novel HTNV budding inhibitor interferes the interaction between viral glycoprotein and host ESCRT accessory protein ALIX. J. Med. Virol. 97, e70182 (2025).

19. Iwasaki, M. et al. Interactome analysis of the lymphocytic choriomeningitis virus nucleoprotein in infected cells reveals ATPase Na+/K+ transporting subunit Alpha 1 and prohibitin as host-cell factors involved in the life cycle of mammarenaviruses. PLoS Pathog. 14, e1006892 (2018).

20. Khamina, K. et al. Characterization of host proteins interacting with the lymphocytic choriomeningitis virus L protein. PLoS Pathog. 13, e1006758 (2017).

21. Engdahl, C., Näslund, J., Lindgren, L., Ahlm, C. & Bucht, G. The Rift Valley Fever virus protein NSm and putative cellular protein interactions. Virol. J. 9, 139 (2012).

22. Rönnberg, T. et al. Searching for cellular partners of hantaviral nonstructural protein NSs: Y2H screening of mouse cDNA library and analysis of cellular interactome. PLoS One 7, e34307 (2012).

23. Dai, S. et al. Interactome profiling of Crimean-Congo hemorrhagic fever virus glycoproteins. Nat. Commun. 14, 7365 (2023).

24. Hou, W. et al. Profiling of SFTS virus and host protein interactions by affinity purification-mass spectrometry. Mol. Immunol. 187, 96–108 (2025).

25. Gordon, D. E. et al. Comparative host-coronavirus protein interaction networks reveal pan-viral disease mechanisms. Science 370, eabe9403 (2020).

26. Shah, P. S. et al. Comparative Flavivirus-host protein interaction mapping reveals mechanisms of dengue and Zika virus pathogenesis. Cell 175, 1931–1945.e18 (2018).

27. Pichlmair, A. et al. Viral immune modulators perturb the human molecular network by common and unique strategies. Nature 487, 486–490 (2012).

28. Batra, J. et al. Protein interaction mapping identifies RBBP6 as a negative regulator of Ebola virus replication. Cell 175, 1917–1930.e13 (2018).

29. Hulswit, R. J. G., Paesen, G. C., Bowden, T. A. & Shi, X. Recent advances in Bunyavirus glycoprotein research: Precursor processing, receptor binding and structure. Viruses 13, 353 (2021).

30. Barr, J. N. Bunyavirus mRNA synthesis is coupled to translation to prevent premature transcription termination. RNA 13, 731–736 (2007).

31. Wang, L. et al. Comparative influenza protein interactomes identify the role of plakophilin 2 in virus restriction. Nat. Commun. 8, 13876 (2017).

32. Haas, K. M. et al. Proteomic and genetic analyses of influenza A viruses identify pan-viral host targets. Nat. Commun. 14, 6030 (2023).

33. Jäger, S. et al. Global landscape of HIV-human protein complexes. Nature 481, 365–370 (2011).

34. Mo, Q., Xu, Z., Deng, F., Wang, H. & Ning, Y.-J. Host restriction of emerging high-pathogenic bunyaviruses via MOV10 by targeting viral nucleoprotein and blocking ribonucleoprotein assembly. PLoS Pathog. 16, e1009129 (2020).

35. Lian, H. et al. The zinc-finger protein ZCCHC3 binds RNA and facilitates viral RNA sensing and activation of the RIG-I-like receptors. Immunity 49, 438–448.e5 (2018).

36. Pichlmair, A. et al. IFIT1 is an antiviral protein that recognizes 5’-triphosphate RNA. Nat. Immunol. 12, 624–630 (2011).

37. Limjindaporn, T. et al. Interaction of dengue virus envelope protein with endoplasmic reticulum-resident chaperones facilitates dengue virus production. Biochem. Biophys. Res. Commun. 379, 196–200 (2009).

38. Daniels, R., Kurowski, B., Johnson, A. E. & Hebert, D. N. N-linked glycans direct the cotranslational folding pathway of influenza hemagglutinin. Mol. Cell 11, 79–90 (2003).

39. Zhang, L.-K. et al. Quantitative proteomic analysis reveals unfolded-protein response involved in severe fever with thrombocytopenia syndrome virus infection. J. Virol. 93, e00308–19 (2019).

40. Kohli, E. et al. Endoplasmic reticulum chaperones in viral infection: Therapeutic perspectives. Microbiol. Mol. Biol. Rev. 85, e0003521 (2021).

41. Yoshizumi, T. et al. Influenza A virus protein PB1-F2 translocates into mitochondria via Tom40 channels and impairs innate immunity. Nat. Commun. 5, 4713 (2014).

42. Freitas, N. et al. The interplays between Crimean-Congo hemorrhagic fever virus (CCHFV) M segment-encoded accessory proteins and structural proteins promote virus assembly and infectivity. PLoS Pathog. 16, e1008850 (2020).

43. Jayabalan, A. K., Griffin, D. E. & Leung, A. K. L. Pro-viral and anti-viral roles of the RNA-binding protein G3BP1. Viruses 15, 449 (2023).

44. Sornprasert, S., Sornjai, W. & Smith, D. R. The interaction of Orthoflavivirus nonstructural proteins 3 and 5 with human fatty acid synthase. PLoS One 20, e0319207 (2025).

45. Kreher, F. et al. The Rift Valley fever accessory proteins NSm and P78/NSm-GN are distinct determinants of virus propagation in vertebrate and invertebrate hosts. Emerg. Microbes Infect. 3, e71 (2014).

46. Duboeuf, M., Legrand, A.-F., Lozach, P.-Y. & Maisse, C. NSs: the multifaceted bunyavirus virulence factor. Npj Viruses 3, 65 (2025).

47. Le May, N. et al. TFIIH transcription factor, a target for the Rift Valley hemorrhagic fever virus. Cell 116, 541–550 (2004).

48. Kainulainen, M., Lau, S., Samuel, C. E., Hornung, V. & Weber, F. NSs virulence factor of Rift Valley fever virus engages the F-box proteins FBXW11 and β-TRCP1 to degrade the antiviral protein kinase PKR. J. Virol. 90, 6140–6147 (2016).

49. Lau, S. & Weber, F. Nuclear pore protein Nup98 is involved in replication of Rift Valley fever virus and nuclear import of virulence factor NSs. J. Gen. Virol. 101, 712–716 (2020).

50. Bar-Peled, L. et al. A Tumor suppressor complex with GAP activity for the Rag GTPases that signal amino acid sufficiency to mTORC1. Science 340, 1100–1106 (2013).

51. Collart, M. A. The Ccr4-Not complex is a key regulator of eukaryotic gene expression: The Ccr4-Not complex. Wiley Interdiscip. Rev. RNA 7, 438–454 (2016).

52. Kim, J. J., Lipatova, Z. & Segev, N. TRAPP complexes in secretion and autophagy. Front. Cell Dev. Biol. 4, 20 (2016).

53. Barnwal, B., Karlberg, H., Mirazimi, A. & Tan, Y.-J. The non-structural protein of Crimean-Congo hemorrhagic fever virus disrupts the mitochondrial membrane potential and induces apoptosis. J. Biol. Chem. 291, 582–592 (2016).

54. Abramson, J. et al. Accurate structure prediction of biomolecular interactions with AlphaFold 3. Nature 630, 493–500 (2024).

55. Baptista, D. et al. AlphaFold models of host-pathogen interactions elucidate the prevalence and structural modes of molecular mimicry. bioRxivorg 2025.06.04.657796 (2025) doi:10.1101/2025.06.04.657796.

56. Rosspopoff, O. & Trono, D. Take a walk on the KRAB side. Trends Genet. 39, 844–857 (2023).

57. Zhu, S. et al. Comprehensive interactome analysis reveals that STT3B is required for N-glycosylation of Lassa virus glycoprotein. J. Virol. 93, e01443–19 (2019).

58. Strazic Geljic, I., et al. Viral interactions with adaptor-protein complexes: A ubiquitous trait among viral species. Int. J. Mol. Sci. 22, 5274 (2021).

59. Russel, D. et al. Putting the pieces together: integrative modeling platform software for structure determination of macromolecular assemblies. PLoS Biol. 10, e1001244 (2012).

60. Sharma, A. K., Pallesen, L. J., Spang, R. J. & Walden, W. E. Cytosolic iron-sulfur cluster assembly (CIA) system: factors, mechanism, and relevance to cellular iron regulation. J. Biol. Chem. 285, 26745–26751 (2010).

61. Upadhyay, A. S. et al. Cellular requirements for iron-sulfur cluster insertion into the antiviral radical SAM protein viperin. J. Biol. Chem. 292, 13879–13889 (2017).

62. Kassube, S. A. & Thomä, N. H. Structural insights into Fe-S protein biogenesis by the CIA targeting complex. Nat. Struct. Mol. Biol. 27, 735–742 (2020).

63. Terasaki, K., Won, S. & Makino, S. The C-terminal region of Rift Valley fever virus NSm protein targets the protein to the mitochondrial outer membrane and exerts antiapoptotic function. J. Virol. 87, 676–682 (2013).

64. Won, S., Ikegami, T., Peters, C. J. & Makino, S. NSm protein of Rift Valley fever virus suppresses virus-induced apoptosis. J. Virol. 81, 13335–13345 (2007).

65. Czabotar, P. E. et al. Bax crystal structures reveal how BH3 domains activate Bax and nucleate its oligomerization to induce apoptosis. Cell 152, 519–531 (2013).

66. Robin, A. Y. et al. Ensemble properties of Bax determine its function. Structure 26, 1346–1359.e5 (2018).

67. Domnick, A. et al. Molecular basis of MHC I quality control in the peptide loading complex. Nat. Commun. 13, 4701 (2022).

68. Wiertz, E. J. et al. The human cytomegalovirus US11 gene product dislocates MHC class I heavy chains from the endoplasmic reticulum to the cytosol. Cell 84, 769–779 (1996).

69. Hill, A. et al. Herpes simplex virus turns off the TAP to evade host immunity. Nature 375, 411–415 (1995).

70. Ishido, S., Wang, C., Lee, B. S., Cohen, G. B. & Jung, J. U. Downregulation of major histocompatibility complex class I molecules by Kaposi’s sarcoma-associated herpesvirus K3 and K5 proteins. J. Virol. 74, 5300–5309 (2000).

71. Bachtel, N. D. et al. HLA-C downregulation by HIV-1 adapts to host HLA genotype. PLoS Pathog. 14, e1007257 (2018).

72. Apps, R. et al. HIV-1 Vpu mediates HLA-C downregulation. Cell Host Microbe 19, 686–695 (2016).

73. Gordon, D. E. et al. A SARS-CoV-2 protein interaction map reveals targets for drug repurposing. Nature 583, 459–468 (2020).

74. White, K. M. et al. Plitidepsin has potent preclinical efficacy against SARS-CoV-2 by targeting the host protein eEF1A. Science 371, 926–931 (2021).

75. Varona, J. F. et al. Preclinical and randomized phase I studies of plitidepsin in adults hospitalized with COVID-19. Life Sci. Alliance 5, e202101200 (2022).

76. Yoshikawa, R., Ishii, Y., Sano, N. & Yasuda, J. Remdesivir as a potent antiviral against prototype and current epidemic Oropouche virus strains (BeAn19991 and PE-IAM4637). Virus Res. 363, 199680 (2026).

77. Furuta, Y. et al. Favipiravir (T-705), a novel viral RNA polymerase inhibitor. Antiviral Res. 100, 446–454 (2013).

78. Ukoaka, B. M. et al. Updated WHO list of emerging pathogens for a potential future pandemic: Implications for public health and global preparedness. Infez. Med. 32, 463–477 (2024).

79. Brohawn, S. G., Leksa, N. C., Spear, E. D., Rajashankar, K. R. & Schwartz, T. U. Structural evidence for common ancestry of the nuclear pore complex and vesicle coats. Science 322, 1369–1373 (2008).

80. Valenstein, M. L. et al. Structure of the nutrient-sensing hub GATOR2. Nature 607, 610–616 (2022).

81. Shen, Q.-T., Ren, X., Zhang, R., Lee, I.-H. & Hurley, J. H. HIV-1 Nef hijacks clathrin coats by stabilizing AP-1:Arf1 polygons. Science 350, aac5137 (2015).

82. Roeth, J. F., Williams, M., Kasper, M. R., Filzen, T. M. & Collins, K. L. HIV-1 Nef disrupts MHC-I trafficking by recruiting AP-1 to the MHC-I cytoplasmic tail. J. Cell Biol. 167, 903–913 (2004).

83. Jia, X. et al. Structural basis of HIV-1 Vpu-mediated BST2 antagonism via hijacking of the clathrin adaptor protein complex 1. Elife 3, e02362 (2014).

84. Zarama, A. et al. Cytomegalovirus m154 hinders CD48 cell-surface expression and promotes viral escape from host natural killer cell control. PLoS Pathog. 10, e1004000 (2014).

85. Strazic Geljic, I., et al. Cytomegalovirus protein m154 perturbs the adaptor protein-1 compartment mediating broad-spectrum immune evasion. Elife 9, e50803 (2020).

86. Ciofi-Baffoni, S., Nasta, V. & Banci, L. Protein networks in the maturation of human iron-sulfur proteins. Metallomics 10, 49–72 (2018).

87. Jeyachandran, A. V. et al. Differential tropisms of old and new world hantaviruses influence virulence and developing host-directed antiviral candidates. PLoS Pathog. 21, e1013401 (2025).

88. Maio, N. et al. Iron-sulfur clusters in SARS-CoV-2 exoribonuclease and methyltransferase complexes: relevance for viral genome proofreading and capping. Nat. Commun. 16, 7585 (2025).

89. Maio, N. et al. Fe-S cofactors in the SARS-CoV-2 RNA-dependent RNA polymerase are potential antiviral targets. Science 373, 236–241 (2021).

90. Maio, N., Heffner, A. L. & Rouault, T. A. Iron-sulfur clusters in viral proteins: Exploring their elusive nature, roles and new avenues for targeting infections. Biochim. Biophys. Acta Mol. Cell Res. 1871, 119723 (2024).

91. Seidel, E. et al. A slowly cleaved viral signal peptide acts as a protein-integral immune evasion domain. Nat. Commun. 12, 2061 (2021).

92. Gewurz, B. E., Wang, E. W., Tortorella, D., Schust, D. J. & Ploegh, H. L. Human cytomegalovirus US2 endoplasmic reticulum-lumenal domain dictates association with major histocompatibility complex class I in a locus-specific manner. J. Virol. 75, 5197–5204 (2001).

93. Ljunggren, H. G. & Kärre, K. In search of the “missing self”: MHC molecules and NK cell recognition. Immunol. Today 11, 237–244 (1990).

94. Pacheco, B., Fernández-Oliva, A., García-Serradilla, M. & Risco, C. Digoxin is a potent inhibitor of Bunyamwera virus infection in cell culture. J. Gen. Virol. 104, (2023).

95. Keck, F. et al. Characterizing the effect of Bortezomib on Rift Valley Fever Virus multiplication. Antiviral Res. 120, 48–56 (2015).

96. Ding, C. et al. High-throughput screening of FDA-approved drug library reveals ixazomib is a broad-spectrum antiviral agent against arboviruses. Viruses 14, 1381 (2022).

97. Buchholz, U. J., Finke, S. & Conzelmann, K.-K. Generation of bovine respiratory syncytial virus (BRSV) from cDNA: BRSV NS2 is not essential for virus replication in tissue culture, and the human RSV leader region acts as a functional BRSV genome promoter. J. Virol. 73, 251–259 (1999).

98. Tilston-Lunel, N. L., Acrani, G. O., Randall, R. E. & Elliott, R. M. Generation of recombinant Oropouche viruses lacking the nonstructural protein NSm or NSs. J. Virol. 90, 2616–2627 (2015).

99. Gunter, K. et al. A reporter Oropouche virus expressing ZsGreen from the M segment enables pathogenesis studies in mice. J. Virol. 98, e0089324 (2024).

100. Galeno, H. et al. First human isolate of Hantavirus (Andes virus) in the Americas. Emerg. Infect. Dis. 8, 657–661 (2002).

101. Barriga, G. P. et al. A rapid method for infectivity titration of Andes hantavirus using flow cytometry. J. Virol. Methods 193, 291–294 (2013).

102. Küey, C., Sittewelle, M., Larocque, G., Hernández-González, M. & Royle, S. J. Recruitment of clathrin to intracellular membranes is sufficient for vesicle formation. Elife 11, e78929 (2022).

103. Ren, X., Farías, G. G., Canagarajah, B. J., Bonifacino, J. S. & Hurley, J. H. Structural basis for recruitment and activation of the AP-1 clathrin adaptor complex by Arf1. Cell 152, 755–767 (2013).

104. Teo, G. et al. SAINTexpress: improvements and additional features in Significance Analysis of INTeractome software. J. Proteomics 100, 37–43 (2014).

105. Verschueren, E. et al. Scoring large-scale Affinity Purification Mass Spectrometry datasets with MiST: Scoring large scale Affinity Purification Mass Spectrometry datasets with MIST. Curr. Protoc. Bioinformatics 49, 8.19.1–8.19.16 (2015).

106. Giurgiu, M. et al. CORUM: the comprehensive resource of mammalian protein complexes-2019. Nucleic Acids Res. 47, D559–D563 (2019).

107. Shannon, P. et al. Cytoscape: a software environment for integrated models of biomolecular interaction networks. Genome Res. 13, 2498–2504 (2003).

108. Yu, G., Wang, L.-G., Han, Y. & He, Q.-Y. clusterProfiler: an R package for comparing biological themes among gene clusters. OMICS 16, 284–287 (2012).

109. Heberle, H., Meirelles, G. V., da Silva, F. R., Telles, G. P. & Minghim, R. InteractiVenn: a web-based tool for the analysis of sets through Venn diagrams. BMC Bioinformatics 16, 169 (2015).

110. Wu, G. & Haw, R. Functional interaction network construction and analysis for disease discovery. Methods Mol. Biol. 1558, 235–253 (2017).

111. Wu, T. et al. clusterProfiler 4.0: A universal enrichment tool for interpreting omics data. Innovation (Camb.) 2, 100141 (2021).

112. Vos, S. M. et al. Architecture and RNA binding of the human negative elongation factor. Elife 5, e14981 (2016).

113. Huang, X. & Aulabaugh, A. Application of fluorescence polarization in HTS assays. Methods Mol. Biol. 565, 127–143 (2009).

114. Saltzberg, D. et al. Modeling biological complexes using Integrative Modeling Platform. Methods Mol. Biol. 2022, 353–377 (2019).

115. Rout, M. P. & Sali, A. Principles for integrative structural biology studies. Cell 177, 1384–1403 (2019).

116. Singh, D. et al. The molecular architecture of the nuclear basket. Cell 187, 5267–5281.e13 (2024).

117. Alber, F. et al. Determining the architectures of macromolecular assemblies. Nature 450, 683–694 (2007).

118. Heldwein, E. E. et al. Crystal structure of the clathrin adaptor protein 1 core. Proc. Natl. Acad. Sci. U. S. A. 101, 14108–14113 (2004).

119. Saltzberg, D. J. et al. Using Integrative Modeling Platform to compute, validate, and archive a model of a protein complex structure. Protein Sci. 30, 250–261 (2021).

120. Kirksey, T. J., Pogue-Caley, R. R., Frelinger, J. A. & Collins, E. J. The structural basis for the increased immunogenicity of two HIV-reverse transcriptase peptide variant/class I major histocompatibility complexes. J. Biol. Chem. 274, 37259–37264 (1999).

121. Case, D. A. et al. AmberTools. J. Chem. Inf. Model. 63, 6183–6191 (2023).

122. Vieyres, G. & Pietschmann, T. Entry and replication of recombinant hepatitis C viruses in cell culture. Methods 59, 233–248 (2013).

123. Ferrés, M. et al. Viral shedding and viraemia of Andes virus during acute hantavirus infection: a prospective study. Lancet Infect. Dis. 24, 775–782 (2024).

