## Supplemental Tables for "Bunyavirus–host interactions reveal convergent immune evasion and broad-spectrum antiviral targets" (from another version of this preprint: version 1, 2026-12-21)

**Table S1. Encoded proteins and their reported functions for selected bunyaviruses**

| Virus | Segment | Protein | Reported or proposed function | Reference |
|---|---|---|---|---|
| LACV | S | N | Viral RNA encapsidation; RNP formation | (1) |
| | S | NSs | IFN antagonism; RNAPII degradation | (2) |
| | M | Gn | Attachment; glycoprotein organization and assembly | (3) |
| | M | NSm | Confers eRF1 dependence;<br>additional functions unresolved | (4) |
| | M | Gc | Class II membrane fusion; viral entry | (3) |
| | L | L | RNA replication; transcription and cap-snatching | (5) |
| OROV | S | N | Viral RNA encapsidation; RNP formation | (6) |
| | S | NSs | IFN antagonism; RNAPII degradation | (7) |
| | M | Gn | Attachment and entry; Glycoprotein trafficking; Golgi assembly and egress | (8) |
| | M | NSm | Function unresolved; theorized to play a role in virion assembly and budding | (9) |
| | M | Gc | Attachment and entry through membrane fusion; glycoprotein assembly | (8) |
| | L | L | RNA replication; transcription and cap-snatching | (10), (5) |
| CCHFV | S | N | Viral RNA encapsidation; RNP formation | (11) |
| | S | NSs | Mitochondrial dysfunction; apoptosis induction | (12) |
| | M | Gn | Attachment/entry; glycoprotein trafficking and assembly | (13) |
| | M | MLD | Modulates glycoprotein incorporation;<br>additional functions unresolved | (14) |
| | M | GP38 | Gc maturation; Golgi trafficking and particle infectivity | (15) |
| | M | NSm | Glycoprotein processing; particle assembly and egress | (14) |
| | M | Gc | Membrane fusion; viral entry | (14) |
| | L | L | RNA replication; cap-snatching; OTU-mediated deubiquitination/deISGylation activity | (16) |
| RVFV | S | N | Viral RNA encapsidation; RNP formation, Induces autophagy, IFN response regulation | (17), (18) |
| | S | NSs | IFN antagonism; host transcriptional suppression; PKR degradation | (19), (20) |
| | M | 78 KDa | Virion incorporation in mosquito cells; vector dissemination | (21,22) |
| | M | NSm | Inhibition of apoptosis; mitochondrial association | (23), (24) |

| | | | | |
|---|---|---|---|---|
| | M | NSm’ | Truncated NSm protein; mitochondrial localization; additional functions unresolved | (21) |
| | M | Gn | Attachment; glycoprotein organization and assembly | (25) |
| | M | Gc | Membrane fusion; viral entry | (25) |
| | L | L | RNA replication; transcription and cap-snatching | (26) |
| SNV | S | N | Viral RNA encapsidation; RNP formation; host mRNA cap-binding, IFN antagonism | (27)<br>(28) |
| | S | NSs | Predicted accessory protein; hypothesized type I IFN antagonist | (29), (30) |
| | M | Gn | Glycoprotein assembly; RNP recruitment; autophagic turnover | (31), (32) |
| | M | Gc | Class II membrane fusion; viral entry | (32) |
| | L | L | RNA replication; transcription and cap-snatching | (27), (33) |

**Table S2. List of Selected Compounds for Antiviral Testing.**

| Compound | HC-PPI | Complex | Treatment | FDA status |
| --- | --- | --- | --- | --- |
| Bempedoic acid | ACLY | ATP-citrate synthase | Hypercholesterolemia | Approved |
| Obefazimod<br>(ABX464) | NCBP1 | Nuclear cap-binding complex<br>CBC | oral anti-inflammatory for moderately-to-severely active ulcerative colitis | Clinical phase 3 complete |
| Bortezomib | PSMC2 | 26 proteasome | Multiple myeloma<br>mantle cell lymphoma | Approved |
| Ixazomib citrate | PSMC2 | 26 proteasome | Multiple myeloma | Approved |
| SNS-032 | CDK9 | p-TEFb, CDK9-cyclin T1 | B cell malignancies | Clinical Phase 1 |
| RGB-286638 | CDK9 | p-TEFb, CDK9-cyclin T1 | Advanced hematological malignancies | Clinical Phase 1 |
| Selinexor | XPO1 | RanGTP<br>nuclear export complex | multiple myeloma<br>diffuse large B-cell lymphoma | Approved |
| Pemrametostat<br>(GSK3326595) | PRMT5 | PRMT5 methylosome | Solid tumors<br>Hematological malignancies | Clinical Phase 1/2 |
| Digitoxin | AT1B3 | Na+/K+-exchanging ATPase | Heart failure<br>Atrial fibrillation | Not approved in US, marketed elsewhere |
| Lanatoside C | AT1B3 | Na+/K+-exchanging ATPase | Heart failure<br>Supraventricular arrhythmia | Not approved in US, marketed elsewhere |
| Istaroxime | AT1B3 | Na+/K+-exchanging ATPase | Acute heart failure<br>Cardiogenic shock | Clinical phase 2/3 |
| Triparanol<br>(MER-29) | DHCR24 | None | Hypercholesterolemia | Withdrawn (cataracts) |
| Eprenetapopt<br>(APR-246) | TP53 | P53 homotetramer | Myelodysplastic syndromes<br>Acute myeloid leukemia | Clinical phase 3 |
| Warfarin | VKORC1 | Vitamin K epoxide reductase | Thromboembolism | Approved |
| Acenocoumarol | VKORC1 | Vitamin K epoxide reductase | Oral anticoagulant | Not approved in US, marketed elsewhere |
| Dicoumarol | VKORC1 | Vitamin K epoxide reductase | Oral anticoagulant | Previously approved in US, discontinued |
| Tecarfarin<br>(ATI-5923) | VKORC1 | Vitamin K epoxide reductase | Atrial fibrillation<br>Mechanical heart valves | Clinical Phase 3 |
| Voclosporin | PPP3CA | Calcineurin-calmodulin | Immunosuppressant<br>Lupus nephritis | Approved |
| Favipiravir<br>(T-705) | vRdRp | None | RdRp inhibitor and mutagen | No |

### Table S1 references:


1. Reguera J, Malet H, Weber F, Cusack S. Structural basis for encapsidation of genomic RNA by La Crosse Orthobunyavirus nucleoprotein. Proc Natl Acad Sci U S A. 2013 Apr 30;110(18):7246–51.

2. Verbruggen P, Ruf M, Blakqori G, Överby AK, Heidemann M, Eick D, et al. Interferon antagonist NSs of La Crosse virus triggers a DNA damage response-like degradation of transcribing RNA polymerase II. J Biol Chem. 2011 Feb 4;286(5):3681–92.

3. Thannickal SA, Spector SN, Stapleford KA. The La Crosse virus class II fusion glycoprotein ij loop contributes to infectivity and replication in vitro and in vivo. J Virol. 2023 Aug 31;97(8):e0081923.

4. Medina KM, Dysinger S, Braun RM, Pokharel SM, Griesman T, Schultz DC, et al. La Crosse virus, but not Jamestown Canyon virus, is dependent on the host translation termination factor eRF1 due to changes in the nonstructural protein NSm. MBio. 2026 July 8;17(7):e0104626.

5. Arragain B, Durieux Trouilleton Q, Baudin F, Provaznik J, Azevedo N, Cusack S, et al. Structural snapshots of La Crosse virus polymerase reveal the mechanisms underlying Peribunyaviridae replication and transcription. Nat Commun. 2022 Feb 16;13(1):902.

6. Murillo JL, Cabral AD, Uehara M, da Silva VM, Dos Santos JV, Muniz JRC, et al. Nucleoprotein from the unique human infecting Orthobunyavirus of Simbu serogroup (Oropouche virus) forms higher order oligomers in complex with nucleic acids in vitro. Amino Acids. 2018 June;50(6):711–21.

7. Jurado-Cobena E, Alkan C, Ikegami T. Oropouche virus NSs protein suppresses host transcription by targeting the RNA polymerase II RPB1 protein. J Virol. 2025 Oct 23;99(10):e0117625.

8. Barbosa NS, Concha JO, daSilva LLP, Crump CM, Graham SC. Oropouche virus glycoprotein topology and cellular requirements for glycoprotein secretion. J Virol. 2023 Jan 31;97(1):e0133122.

9. Jurado-Cobena E, Ikegami T. Efficient expression of Oropouche virus nonstructural proteins NSs and NSm. Methods Mol Biol. 2025;2893:273–83.

10. Aquino VH, Moreli ML, Moraes Figueiredo LT. Analysis of oropouche virus L protein amino acid sequence showed the presence of an additional conserved region that could harbour an important role for the polymerase activity. Arch Virol. 2003 Jan;148(1):19–28.

11. Wang Y, Dutta S, Karlberg H, Devignot S, Weber F, Hao Q, et al. Structure of Crimean-Congo hemorrhagic fever virus nucleoprotein: superhelical homo-oligomers and the role of caspase-3 cleavage. J Virol. 2012 Nov;86(22):12294–303.

12. Barnwal B, Karlberg H, Mirazimi A, Tan YJ. The non-structural protein of Crimean-Congo hemorrhagic fever virus disrupts the mitochondrial membrane potential and induces apoptosis. J Biol Chem. 2016 Jan 8;291(2):582–92.

13. Haferkamp S, Fernando L, Schwarz TF, Feldmann H, Flick R. Intracellular localization of Crimean-Congo Hemorrhagic Fever (CCHF) virus glycoproteins. Virol J. 2005 Apr 25;2(1):42.

14. Freitas N, Enguehard M, Denolly S, Levy C, Neveu G, Lerolle S, et al. The interplays between Crimean-Congo hemorrhagic fever virus (CCHFV) M segment-encoded accessory proteins and structural proteins promote virus assembly and infectivity. PLoS Pathog. 2020 Sept 21;16(9):e1008850.

15. Mishra AK, Moyer CL, Abelson DM, Deer DJ, El Omari K, Duman R, et al. Structure and characterization of Crimean-Congo hemorrhagic fever virus GP38. J Virol. 2020 Mar 31;94(8):e02005-19.

16. Wang D, Yang G, Liu B. Structure of Crimean-Congo haemorrhagic fever virus RNA polymerase. Nat Microbiol. 2026 June;11(6):1711–21.

17. Le May N, Gauliard N, Billecocq A, Bouloy M. The N terminus of Rift Valley fever virus nucleoprotein is essential for dimerization. J Virol. 2005 Sept;79(18):11974–80.

18. Zhu X, Guan Z, Fang Y, Zhang Y, Guan Z, Li S, et al. Rift Valley fever virus nucleoprotein triggers autophagy to dampen antiviral innate immune responses. J Virol. 2023 Apr 27;97(4):e0181422.

19. Ly HJ, Ikegami T. Rift Valley fever virus NSs protein functions and the similarity to other bunyavirus NSs proteins. Virol J. 2016 July 2;13(1):118.

20. Ikegami T, Narayanan K, Won S, Kamitani W, Peters CJ, Makino S. Rift Valley fever virus NSs protein promotes post-transcriptional downregulation of protein kinase PKR and inhibits eIF2alpha phosphorylation. PLoS Pathog. 2009 Feb;5(2):e1000287.

21. Kreher F, Tamietti C, Gommet C, Guillemot L, Ermonval M, Failloux AB, et al. The Rift Valley fever accessory proteins NSm and P78/NSm-GN are distinct determinants of virus propagation in vertebrate and invertebrate hosts. Emerg Microbes Infect. 2014 Oct 1;3(10):e71.

22. Weingartl HM, Zhang S, Marszal P, McGreevy A, Burton L, Wilson WC. Rift Valley fever virus incorporates the 78 kDa glycoprotein into virions matured in mosquito C6/36 cells. PLoS One. 2014 Jan 28;9(1):e87385.

23. Won S, Ikegami T, Peters CJ, Makino S. NSm protein of Rift Valley fever virus suppresses virus-induced apoptosis. J Virol. 2007 Dec;81(24):13335–45.

24. Terasaki K, Won S, Makino S. The C-terminal region of Rift Valley fever virus NSm protein targets the protein to the mitochondrial outer membrane and exerts antiapoptotic function. J Virol. 2013 Jan;87(1):676–82.

25. Halldorsson S, Li S, Li M, Harlos K, Bowden TA, Huiskonen JT. Shielding and activation of a viral membrane fusion protein. Nat Commun. 2018 Jan 24;9(1):349.

26. Wang X, Hu C, Ye W, Wang J, Dong X, Xu J, et al. Structure of rift Valley fever virus RNA-dependent RNA polymerase. J Virol. 2022 Feb 9;96(3):e0171321.

27. Mir MA, Duran WA, Hjelle BL, Ye C, Panganiban AT. Storage of cellular 5’ mRNA caps in P bodies for viral cap-snatching. Proc Natl Acad Sci U S A. 2008 Dec 9;105(49):19294–9.

28. Cimica V, Dalrymple NA, Roth E, Nasonov A, Mackow ER. An innate immunity-regulating virulence determinant is uniquely encoded by the Andes virus nucleocapsid protein. MBio. 2014 Feb 18;5(1):e01088-13.

29. Meissner JD, Rowe JE, Borucki MK, St Jeor SC. Complete nucleotide sequence of a Chilean hantavirus. Virus Res. 2002 Oct;89(1):131–43.

30. Gallo G, Caignard G, Badonnel K, Chevreux G, Terrier S, Szemiel A, et al. Interactions of viral proteins from pathogenic and low or non-pathogenic orthohantaviruses with human type I interferon signaling. Viruses. 2021 Jan 19;13(1):140.

31. Hussein ITM, Cheng E, Ganaie SS, Werle MJ, Sheema S, Haque A, et al. Autophagic clearance of Sin Nombre hantavirus glycoprotein Gn promotes virus replication in cells. J Virol. 2012 July;86(14):7520–9.

32. Cifuentes-Muñoz N, Salazar-Quiroz N, Tischler ND. Hantavirus Gn and Gc envelope glycoproteins: key structural units for virus cell entry and virus assembly. Viruses. 2014 Apr 21;6(4):1801–22.

33. Meier K, Thorkelsson SR, Durieux Trouilleton Q, Vogel D, Yu D, Kosinski J, et al. Structural and functional characterization of the Sin Nombre virus L protein. PLoS Pathog. 2023 Aug 7;19(8):e1011533.
